# Zero-Burial Background Calibration for Protein Stability Prediction Across Modeling Paradigms

**DOI:** 10.64898/2026.12.01.770148

**Authors:** Yijie Ren, Zhenya Chen, Yi-Xin Huo

## Abstract

Self-supervised protein models trained on natural sequences or structures are widely used to predict mutational effects on protein folding stability. However, amino acid frequencies in natural proteins are shaped not only by folding stability but also by solubility, metabolic cost, and functional interactions. These models inherit natural amino acid preferences and therefore systematically favor or penalize specific amino acids when predicting stability. To estimate this background contribution without stability labels, we construct a statistical reference state by extrapolating residue log-frequencies in folded proteins to the zero-burial limit as a function of non-local contact density. Without parameter tuning, zero-burial calibration increases the mean Spearman correlation across eight self-supervised models from 0.575 to 0.666 on MegaScale. The improvements extend to two external benchmarks, with zero-burial calibration outperforming alternative label-free reference states across all three benchmarks. The estimated background prior also closely matches the average amino acid compositional shifts observed in supervised stability models. By contrast, removing this background prior reduces predictive performance for binding and expression at solvent-exposed sites. These findings clarify the role of natural amino acid preferences across prediction tasks and provide a practical approach to improving folding stability prediction with self-supervised protein models.

## 1 Introduction

Predicting how amino acid substitutions alter protein folding free energy (ΔΔ*G*) or melting temperature (Δ*T*_m_) is central to protein engineering and variant interpretation, yet experimental measurements cover only a small fraction of mutational space. To evaluate variants at scale, self-supervised protein models trained on natural sequences or structures are widely used in a zero-shot setting, typically estimating mutational effects from log-probability differences between mutant and wild-type amino acids [1–4]. This strategy relies on the close relationship between protein evolution and folding stability [5]. However, amino acid preferences in natural proteins are shaped by multiple cellular selection pressures beyond folding stability, including solubility and aggregation avoidance [6], amino acid biosynthetic costs [7], translational efficiency [8], and functional molecular interactions [9, 10]. Using large-scale experimental measurements of protein folding stability, Tsuboyama *et al*. estimated that glutamate is 32 times more likely than tryptophan to occur as the wild-type residue at a given site, even when the corresponding variants are equally stable [9]. Self-supervised models inherit these natural amino acid preferences as a background prior. Although relevant to modeling natural proteins, this prior may introduce a systematic compositional bias when model scores are used to predict folding stability.

To account for background amino acid preferences without additional training, several approaches have introduced reference distributions analogous to reference states in classical statistical potentials of mean force [11, 12]. Empirical residue frequencies provide a straightforward reference [13], although frequencies derived from folded proteins reflect both background preferences and structural constraints. Amino acid frequencies from intrinsically disordered regions have also been used to approximate an unfolded-state reference for inverse folding models [14, 15]. Alternatively, reference distributions can be estimated from model-derived probabilities, either through single-residue queries that remove the surrounding structural context [16] or through per-protein sequence marginals coupled with adaptive background correction [17]. These approaches differ in their underlying reference assumptions and their dependence on specific models or protein sequences. It remains unclear whether a common background reference can be estimated directly from folded protein structures without stability labels and transferred across distinct modeling paradigms without parameter tuning.

Our central hypothesis is that, in the absence of structural compatibility constraints, amino acid frequencies in natural proteins reflect their non-structural background preferences. Although such an unconstrained reference ensemble is not directly available, folded proteins contain residues that experience varying degrees of structural constraint. Solvent-exposed residues, in particular, generally experience weaker non-local packing constraints than buried residues [18] and therefore provide a starting point for estimating the background distribution. Directly sampling residues above a solvent-accessibility threshold, however, involves a trade-off between minimizing packing contributions and retaining sufficient statistical coverage. Rather than imposing a discrete exposure threshold, we propose to estimate the background distribution by tracking empirical residue log-frequencies along a continuous non-local backbone contact density coordinate and extrapolating to the zero-burial limit. This approach provides an effective background reference under vanishing non-local packing constraints while relying solely on structural statistics from folded proteins.

In this study, we construct a zero-burial background reference from non-redundant CATH protein domains [19] and apply it to self-supervised protein models without parameter tuning. We demonstrate that this reference reduces shared amino acid compositional bias and improves stability ranking and stabilizing-variant prioritization across distinct modeling paradigms and stability benchmarks [9, 20, 21], outperforming alternative label-free references. We further investigate the consequences of removing natural amino acid preferences for other mutational phenotypes, as well as the correspondence between this background reference and the compositional shifts observed in supervised stability models. Together, these analyses establish zero-burial background calibration as a model-independent approach to stability prediction and clarify the target-dependent role of natural amino acid preferences.

## 2 Theory and Methods

### 2.1 Reference-State Formulation

Given a sequence or structural context *x*, a probabilistic protein model scores a single amino acid substitution using the conditional log-probability ratio *s*_raw_ between the mutant (mt) and wild-type (wt) residues. Introducing a context-independent reference distribution *P*_0_(*a*), analogous to reference states in statistical potentials of mean force [11, 12], allows this score to be decomposed into a reference-normalized score and a one-body background term:

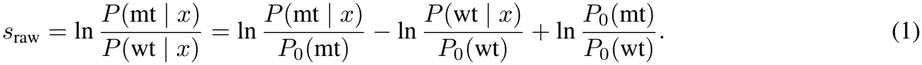

If *P*_0_(*a*) approximates the amino acid background prior inherited from natural proteins, subtracting the background term can reduce its contribution to mutation scores. For a variant scored according to the model-specific protocol in Section 2.3, we define the calibrated score *s*_cal_ as

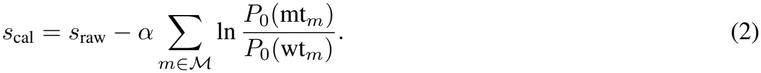

Here, *ℳ* denotes the mutated sites, wt_*m*_ and mt_*m*_ are the wild-type and mutant amino acids at site *m*, and *α* controls the correction strength. Unit weight follows naturally from eq 1 for unaveraged natural log-probability differences. We use *α* = 1 for the primary zero-shot evaluations without tuning against experimental stability data. By construction, the background correction changes sign upon reversal of a substitution and cancels in mutational epistasis, modifying only the additive component of mutation scores.

To approximate the background reference in the absence of structural compatibility constraints, we take the limit of vanishing non-local packing density. Within the low-to-moderate burial regime, we describe the dependence of amino acid frequencies on non-local packing density *n* using an effective statistical model:

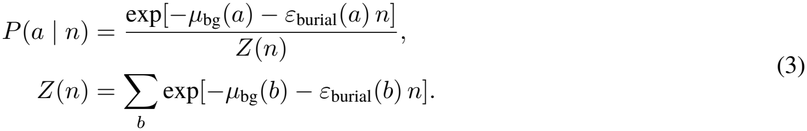

The dimensionless parameters *µ*_bg_(*a*) and *ε*_burial_(*a*) represent the effective background term and its packing-dependent coefficient, respectively; the sum over *b* covers the 20 standard amino acids. Taking logarithms separates an amino acid-specific linear term from the common normalization term *−* ln *Z*(*n*). Although the latter may be nonlinear, weighted least-squares (WLS) fitting with common bin centers *x*_*k*_ and weights *N*_*k*_ defines a shared linear intercept operator *L*_0_. Applying it to eq 3 yields

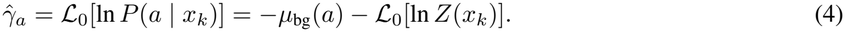

The normalization term thus contributes the same shift to every fitted intercept and cancels when the exponentiated intercepts are normalized (eq 7). Under the effective model in eq 3, this recovers *P* (*a* | *n* = 0), providing a statistical basis for estimating a background reference at vanishing non-local packing density.

### 2.2 Zero-Burial Reference and Baseline Controls

The reference was estimated from 32,757 non-redundant protein domains in the CATH v4.3 S40 set [19]. To quantify the packing density in eq 3, we calculated a continuous soft contact density from C_*α*_ coordinates. For residue *i*, the non-local neighbor set *N*_nl_(*i*) includes residues on other chains and residues on the same chain separated by at least three sequence positions (|*i − j*| *≥* 3). The soft contact density is

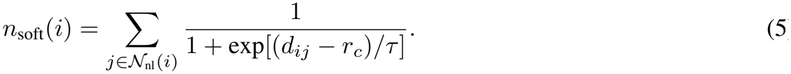

Here, *d*_*ij*_ is the Euclidean distance between the two C_*α*_ atoms, *r*_*c*_ is the midpoint of the contact function, and *τ* controls the width of its transition. We used *r*_*c*_ = 8.0 Å and *τ* = 1.0 Å.

Residues were grouped into contact-density bins of width 0.25. For bin *k, x*_*k*_ denotes its center, *C*_*a,k*_ the count of amino acid *a*, and *N*_*k*_ the total residue count. Empirical log-frequencies were calculated with a pseudocount of 0.5 per amino acid and fitted by WLS:

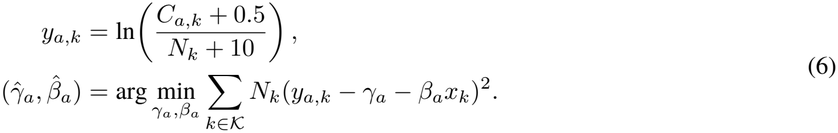

The fit used common bins *K* with *x*_*k*_ *≤* 6.0 and *N*_*k*_ *≥* 500 and weights proportional to the bin counts. The zero-burial reference was obtained by normalizing the exponentiated intercepts:

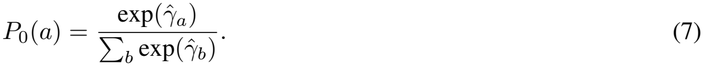

We estimated the reference without experimental stability labels. Supporting Information Section S1 describes the resampling and sensitivity analyses.

To compare zero-burial extrapolation against existing label-free alternatives, we evaluated empirical frequency references and model-derived controls. Three types of fixed empirical references were applied directly via eq 2 at *α* = 1: unstratified residue frequencies across all CATH domains (global frequency) [13], curated intrinsically disordered-region frequencies from MobiDB [14, 15], and direct CATH surface frequencies computed at discrete relative solvent accessibility (RSA) thresholds of 0.5, 0.7, and 0.8 (RSA *≥* threshold). Model-derived controls comprised a fixed decoder reference and a protein-adaptive method. For the fixed control, we transferred the published global single-residue (*L* = 1) ProteinMPNN distribution—obtained by querying an isolated residue without surrounding structural context—across all core models via eq 2 [16]. For the adaptive control, we used only the gated background correction of VenusREM-Harness (VRH-Gated) [17]. For each protein, VRH-Gated averages the probability of each amino acid across sequence positions and takes the logarithm of each mean. It then standardizes these values across the 20 amino acids and scales the correction by a positional coherence gate. Detailed formulations and implementations for all controls are provided in Section S1.1.

### 2.3 Protein Models and Scoring Protocols

The primary evaluation covered six modeling paradigms without stability supervision: sequence language modeling (ESM-2 650M) [4], evolutionary modeling (GEMME) [22], Potts modeling (StructureDCA) [23], inverse folding (ESM-IF1 and ProteinMPNN) [2, 3], local graph modeling (Pythia) [24], and multimodal modeling (ProSST-2048 and S3F) [25, 26]. Probabilistic models were scored using unaveraged natural log-probability differences from masked marginals or full-sequence likelihoods, as appropriate. GEMME and StructureDCA retained their native scoring formulations. All self-supervised model scores were oriented toward greater sequence or structural compatibility before applying eq 2. Stability evaluation used destabilization-oriented scores: positive ΔΔ*G*_destab_ (kcal mol^*−*1^) or *−*Δ*T*_m_ (^*°*^C) indicates destabilization, and compatibility-oriented predictions were negated accordingly. ProteinGym retained its original fitness-oriented convention.

To examine the relationship between background calibration and stability-specific training, we included ThermoMPNN [27], SPURS [28], Stability Oracle [29], and ProteinDPO [30], together with additional learning-based and non-neural stability models. Model configurations, extended evaluations, and scoring protocols are provided in Table S1 and Section S1.

### 2.4 Benchmark Datasets

For large-scale evaluation of folding stability across all six modeling paradigms, we used the MegaScale 238 subset curated by Tsishyn *et al*. [9, 23], which retains 238 natural protein domains with sufficient multiple sequence alignment (MSA) depth so that MSA-based and sequence- or structure-based models could be evaluated on the same domains. FireProt (HF) and MegaScale-filtered ThermoMutDB 2.0, denoted ThermoMutDB 2.0 (HF), provided complementary stability measurements mapped to experimental structures [20, 21]. For ThermoMutDB 2.0 (HF), we excluded 61 chains with at least 25% sequence identity to a sequence in the MegaScale wild-type domain library, retaining 411 chains and 8,169 records. For FireProt (HF), we used the published homology-free benchmark [27]. Free energy and melting temperature changes were evaluated separately because they measure distinct thermodynamic quantities. ProteinGym 217 was used to assess phenotype dependence [31]. Benchmark sizes, mutation depths, and dataset-specific aggregation protocols (including CD-HIT 80% sequence clustering on MegaScale 238 [32]) are summarized in Table S2 and Section S1.

Low-homology control subsets retained proteins sharing less than 30% global sequence identity with the CATH v4.3 reference set. RSA was calculated using the Shrake–Rupley algorithm [33] and the maximum solvent-accessible areas of Tien *et al*. [34]. MegaScale and ProteinGym used common RSA strata: core (RSA *<* 0.2), intermediate (0.2 *≤* RSA *<* 0.5), and surface (RSA *≥* 0.5). Dataset curation, structural mapping, and filtering procedures are described in Section S1.

### 2.5 Evaluation and Statistical Analysis

Prediction performance was assessed primarily using Spearman’s rank correlation coefficient (*ρ*), supplemented by Pearson’s correlation coefficient (*r*). Stabilizing mutation identification was evaluated using AUROC and the stabilizing mutation hit rate, defined as the fraction of experimentally stabilizing variants among the top-ranked candidates. Stabilizing mutations were identified by negative ΔΔ*G*_destab_ or positive Δ*T*_m_. Candidate budgets ranged from 5% to 30%. Paired cluster bootstrap resampling was used to estimate 95% confidence intervals.

Amino acid-specific prediction bias was assessed on MegaScale 238 single mutants by independently standardizing model scores and experimental measurements in the destabilization direction within each domain and averaging their differences by mutant amino acid across domains containing the corresponding substitutions. Bias magnitude was quantified by the root mean square of the 20 amino acid-specific mean residuals, and alignment with the reference by Pearson correlation with its negative log-frequencies.

We compared ThermoMPNN and ProteinDPO with their respective pretrained models, ProteinMPNN and ESM-IF1. For each model, we standardized destabilization scores for all possible single substitutions within each of the 411 ThermoMutDB 2.0 (HF) chains. We subtracted the supervised scores from the pretrained scores and averaged the differences first by mutant amino acid within each chain and then equally across chains.

For the phenotype analysis, ProteinGym single-mutant measurements were standardized within each assay, centered within each mutated site, and pooled by mutant amino acid within each phenotype and RSA stratum. The resulting amino acid profiles were compared with the negative log-frequencies of the background reference using Pearson correlation.

Reference weight sensitivity was examined as a complementary post hoc diagnostic over fixed weight grids. Full evaluation and diagnostic protocols are provided in Section S1.

## 3 Results

### 3.1 Shared Amino Acid Compositional Bias across Models

To examine how natural amino acid preferences affect stability prediction, we compared model scores with experimental measurements for single mutants in MegaScale 238. Despite their distinct modeling paradigms, all eight core models exhibit similar amino acid-specific residual profiles, with a median pairwise Pearson correlation of 0.891 (Figure 1A). Substitutions to tryptophan and cysteine tend to be predicted as more destabilizing than indicated by experimental measurements, whereas substitutions to glutamate, aspartate, and glycine show the opposite tendency. The similarity of these profiles suggests that models trained on natural proteins share amino acid preferences that contribute to the observed bias.

**Figure 1:**
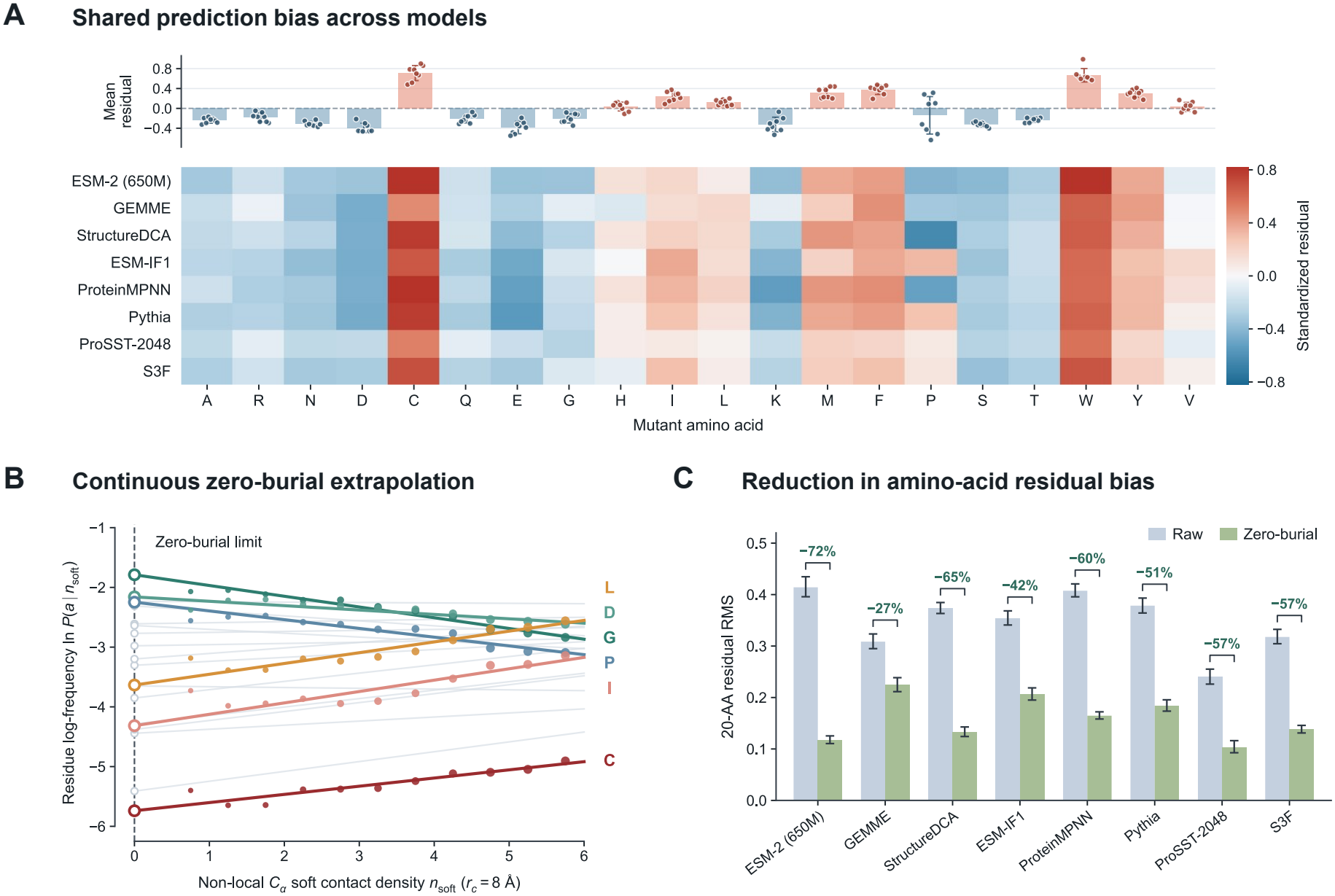
Shared amino acid compositional bias across modeling paradigms and continuous zero-burial calibration. (A) Mean single-mutant residuals, defined as differences between independently standardized model scores and experimental values (*s*_*z*_ *− y*_*z*_), both oriented toward destabilization and macro-averaged across MegaScale 238 domains, grouped by mutant amino acid for the eight core models. Bars show model means for each amino acid, and error bars indicate one standard deviation across models. Points and heatmap cells show individual model residuals. (B) Weighted least-squares fits (solid lines, bin centers *x*_*k*_ *≤* 6.0) of binned empirical residue log-frequencies ln *P* (*a* | *n*_soft_) (filled circles) against non-local C_*α*_ soft contact density across CATH v4.3 domains. Six amino acids are highlighted in color, and the remaining 14 are shown in gray. Open circles at zero contact density indicate the extrapolated intercepts. (C) 20-amino-acid residual root-mean-square (RMS) bias on MegaScale 238 before (*Raw*) and after unit-weight (*Zero-burial*) calibration; error bars denote 95% cluster-bootstrap confidence intervals computed from shared cluster resamples and brackets indicate percentage reductions.

Natural amino acid frequencies reflect both structural compatibility and other selection pressures. Following the reference-state formulation in Section 2.1, we estimated the background distribution by extrapolating the dependence of residue log-frequencies on non-local packing density in CATH domains to the zero-burial limit (Figure 1B). The frequency trends of different amino acids contrast with one another: leucine and isoleucine become more prevalent with increasing packing density, whereas glycine and aspartate become less prevalent. The extrapolation reduces the modeled packing-dependent contribution to the reference distribution. The resulting negative log-frequencies closely agree with the non-stability amino acid offsets inferred by Tsuboyama *et al*. from experimental folding stability measurements, with a Pearson correlation of 0.953 across the 19 non-cysteine amino acids (Table S3) [9]. The zero-burial reference also correlates strongly with the residual profiles of all eight models, with *r* ranging from 0.825 to 0.959, supporting a link between their shared prediction bias and natural amino acid preferences beyond folding stability.

We then applied this single background reference with unit weight to all eight models. Amino acid-specific residual bias decreases in every model, with the mean root-mean-square (RMS) residual falling from 0.349 to 0.158, a reduction of approximately 55% (Figure 1C). The reduction across all eight models suggests that a single reference derived from protein structures captures a substantial component of their shared compositional bias.

### 3.2 Improved Stability Prediction across Models and Benchmarks

We next examined whether reducing compositional bias translates into more accurate stability predictions. On MegaScale 238, zero-burial calibration improves the cluster-weighted Spearman correlation in all eight models, raising the mean from 0.575 to 0.666 (Figure 2A). All eight improvements have positive paired cluster-bootstrap 95% confidence intervals (Table S4). Six calibrated models exceed the correlation of the strongest uncalibrated model, ProSST-2048 (0.633). ProteinMPNN, for example, improves from 0.612 to 0.729.

**Figure 2:**
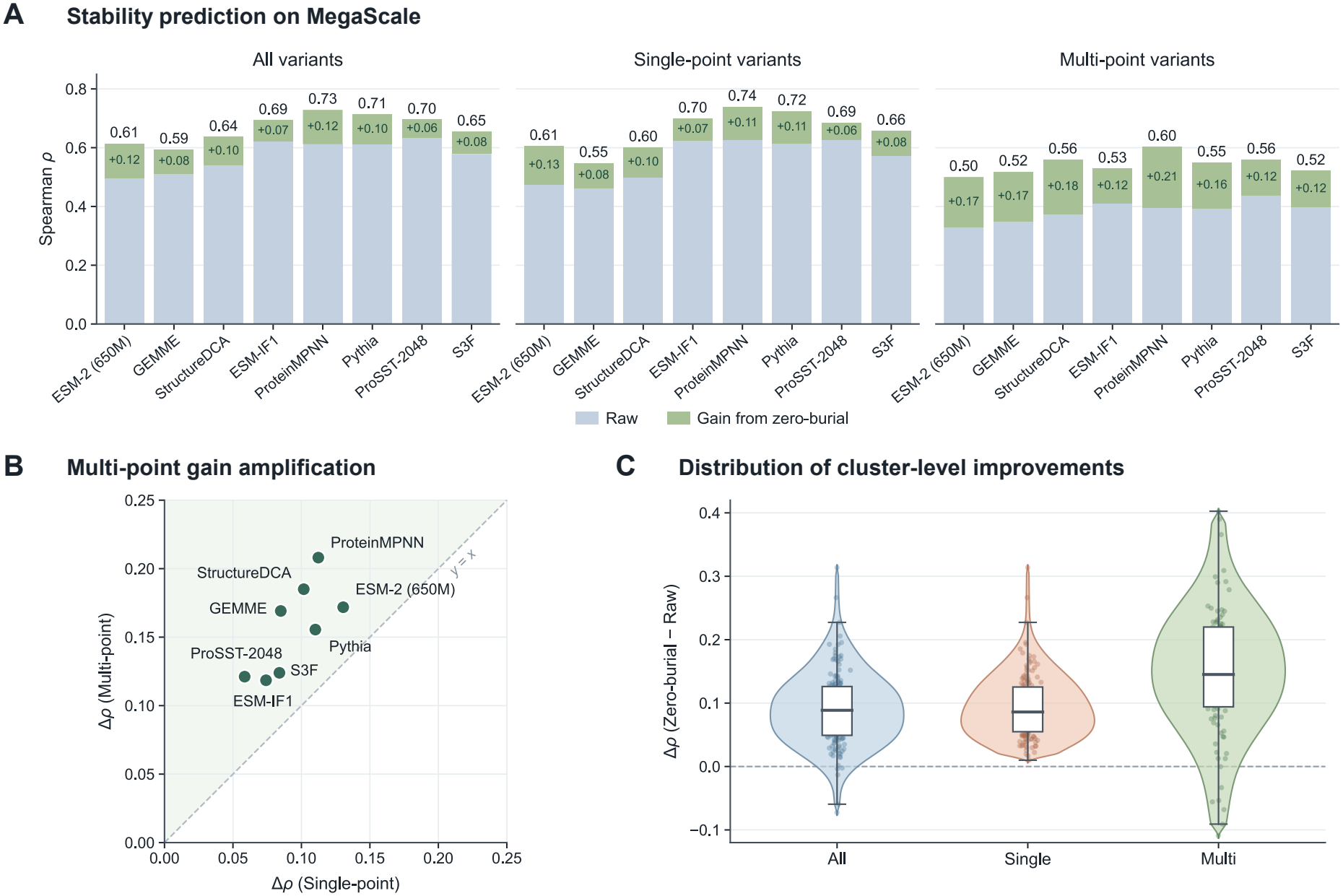
Zero-burial calibration improves stability ranking on MegaScale 238 and amplifies gains on multi-point variants. (A) Cluster-weighted Spearman’s *ρ* across the eight core models on All, Single-point, and Multi-point variants; values above each bar report calibrated *ρ*, and signed numbers inside the green segments report gains (Δ*ρ*). (B) Single-point versus Multi-point Spearman gains (Δ*ρ*) relative to the dashed *y* = *x* diagonal, where each point represents one core model. (C) Each point represents the mean Δ*ρ* across models for one sequence cluster (*n* = 154 clusters for All and Single; *n* = 104 clusters for Multi). Violin widths indicate density. Boxes span the interquartile range (IQR), center lines mark medians, and whiskers extend to the most extreme values within 1.5*×* IQR of the quartiles.

All eight models show larger gains for multi-point variants than for single-point variants, with mean Spearman gains of 0.157 and 0.095, respectively (Figure 2B). The background terms in eq 2 add across mutated sites, so several substitutions can jointly alter a variant’s rank without changing the epistatic component of its score.

The gains extend across sequence clusters (Figure 2C). For all variants combined, calibration increases the mean Spearman correlation across models in 149 of 154 clusters. When evaluated separately, single-point variants show gains in all 154 clusters and multi-point variants in 97 of 104 clusters. For single-point variants, the improvement also extends across all three RSA strata (Figure S1A).

To assess how well the reference generalizes to experimental protein structures, we applied it to two external benchmarks without refitting. The mean Spearman correlation increases from 0.438 to 0.502 on FireProt (HF) and from 0.369 to 0.414 on ThermoMutDB 2.0 (HF). For each of the eight models on both benchmarks, the paired bootstrap 95% confidence interval for the gain lies above zero (Figure 3A and Table S4).

**Figure 3:**
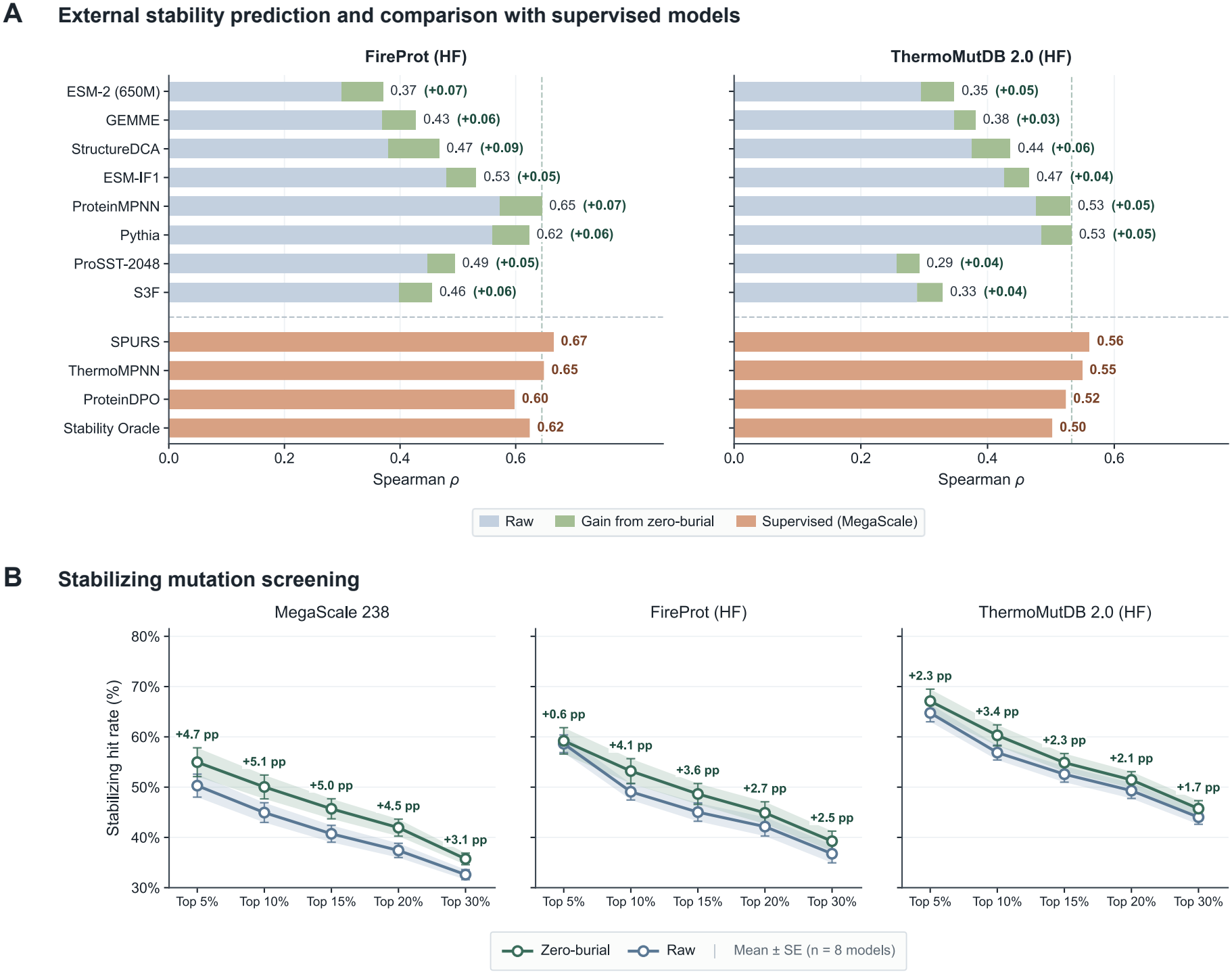
Generalization to independent experimental-structure benchmarks, comparison with supervised stability models, and stabilizing variant screening. (A) Spearman’s *ρ* before (*Raw*) and after zero-burial calibration across the eight core self-supervised models (Table S4), compared with four MegaScale-supervised stability models on homology-free (HF) FireProt and ThermoMutDB 2.0 benchmarks; values beside each self-supervised bar report calibrated *ρ* with calibration gains in parentheses, and vertical dashed lines mark the highest calibrated self-supervised correlation in each benchmark. (B) Stabilizing mutation hit rates among the top 5–30% of ranked candidates across the three benchmarks. Hit rates represent the fraction of experimentally stabilizing variants among selected candidates. Results are shown as means *±* standard errors (SE) across the eight core models, with percentage-point gains (pp) labeled above.

We compared the calibrated models with four models trained on MegaScale stability measurements (Figure 3A). SPURS achieves the highest correlation on both benchmarks, followed by ThermoMPNN. On FireProt (HF), calibrated ProteinMPNN reaches 0.645, close to ThermoMPNN at 0.649. On ThermoMutDB 2.0 (HF), Pythia and ProteinMPNN are the strongest calibrated self-supervised models. Both outperform ProteinDPO and Stability Oracle.

The gains persist in within-protein analyses (Table S4). Calibration also improves predictions on subsets with less than 30% global sequence identity to the CATH reference set (Figure S1B). The improvements extend to all 30 self-supervised models evaluated on ProteinGym Stability and all 16 evaluated on FireProt (HF) (Figure S2A,B).

To assess the practical relevance of these gains, we further evaluated the prioritization of stabilizing mutations under limited screening budgets. Zero-burial calibration increases the mean stabilizing mutation hit rate across all three stability benchmarks over the evaluated candidate selection budgets (Figure 3B). Among the top 10% of ranked candidates, the mean hit rate increases by 3.4–5.1 percentage points across the three benchmarks (Table S4). On MegaScale 238, for instance, the increase from 44.9% to 50.0% corresponds to approximately five additional stabilizing variants per 100 candidates selected from the pooled variant set. Mean Pearson correlation and AUROC for identifying stabilizing variants also increase on all three benchmarks (Table S4).

### 3.3 Comparison with Alternative Background References

We compared the zero-burial reference with background distributions derived from empirical amino acid frequencies and model outputs. Among the five other fixed references in Figure 4A, the CATH surface reference (RSA *≥* 0.5) most closely resembles the zero-burial reference. Their negative log-frequencies have a Pearson correlation of 0.939 across the 20 amino acids, compared with 0.713 for global CATH frequencies and 0.708 for MobiDB.

**Figure 4:**
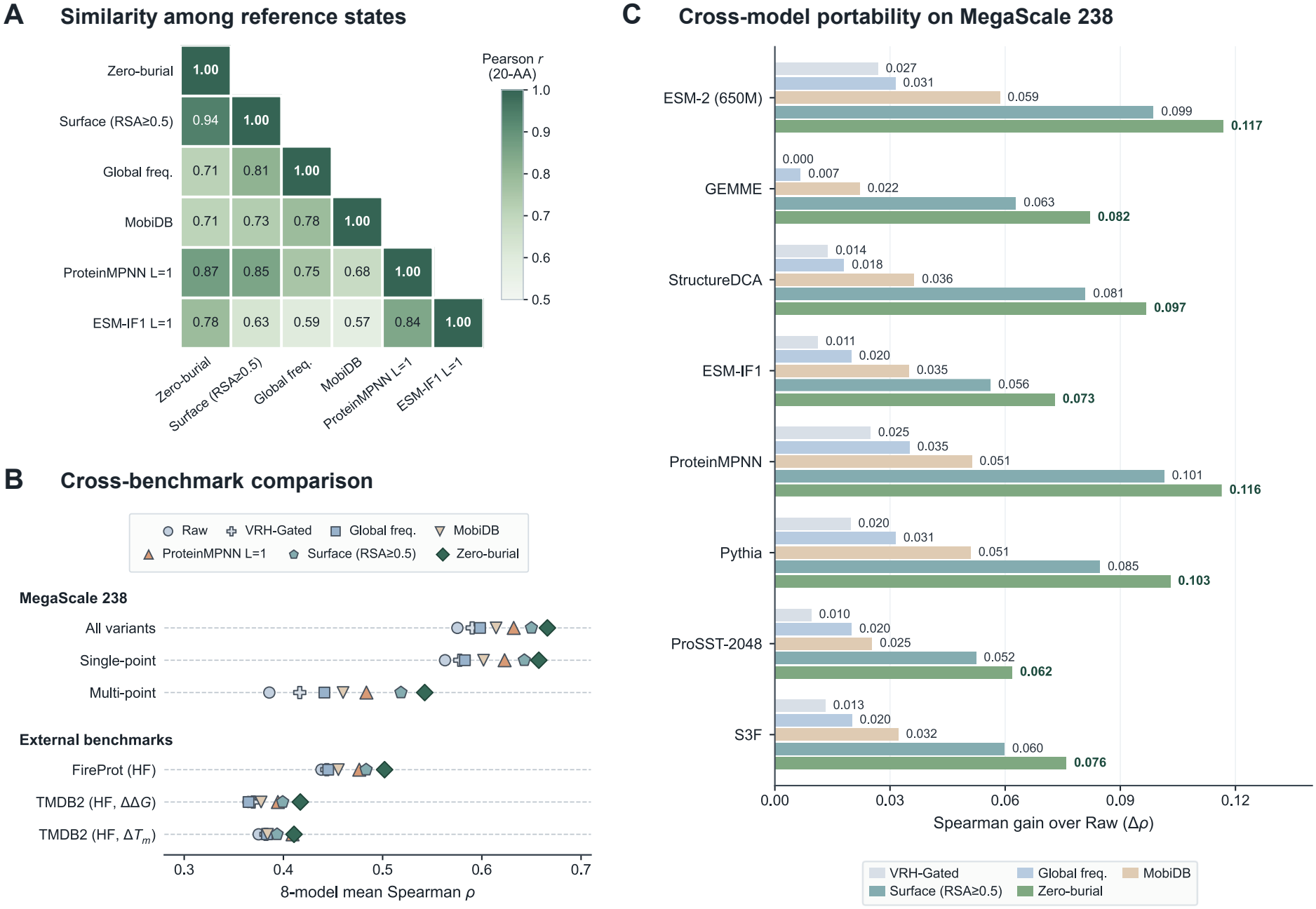
Comparison with alternative label-free background references across models and stability benchmarks. (A) Pairwise 20-amino-acid Pearson correlations among the negative log-frequencies (*−* ln *P*_ref_) of the six fixed reference amino acid distributions. (B) Eight-model mean Spearman’s *ρ* across MegaScale 238 (All, Single-point, and Multi-point), FireProt (HF), and ThermoMutDB 2.0 (HF; ΔΔ*G* and Δ*T*_m_; abbreviated TMDB2 in panel labels) comparing Raw, VenusREM-Harness gated background correction (VRH-Gated), global CATH frequencies (Global freq.), MobiDB, transferred single-residue (*L* = 1) ProteinMPNN, direct CATH surface frequencies at relative solvent accessibility RSA *≥* 0.5, and Zero-burial. (C) Cross-model Spearman gains (Δ*ρ* over Raw; MegaScale 238 All variants) across all eight core models comparing VRH-Gated, Global freq., MobiDB, direct CATH Surface (RSA *≥* 0.5), and Zero-burial.

We next evaluated how the choice of reference affects stability prediction (Figure 4B). On MegaScale 238, correcting for global CATH frequencies raises the mean Spearman correlation from 0.575 to 0.598. The MobiDB and single-residue ProteinMPNN references yield further improvements. Zero-burial calibration gives the highest mean correlation on each of the three benchmarks among the methods compared, including the protein-specific VRH-Gated correction [17].

Given the similarity between the surface and zero-burial references, we asked whether selecting more exposed residues could reproduce the gains from extrapolation. On MegaScale 238, the surface reference yields a mean correlation of 0.650 at both RSA thresholds of 0.5 and 0.7. Increasing the threshold to 0.8 lowers the correlation to 0.641 (Table S5). More stringent thresholds restrict the sample to progressively fewer residues. Zero-burial extrapolation instead uses the variation in amino acid frequencies across a range of packing densities. It yields a mean correlation of 0.666 and improves on the RSA *≥* 0.5 surface reference in all eight models, with additional Spearman gains of 0.009–0.019 (Figure 4C).

To separate the effect of reference choice from that of correction strength, we retrospectively optimized *α* for each model and fixed reference on MegaScale 238 (Table S5). The best alternatives, the surface references at RSA thresholds of 0.5 and 0.7, both reach 0.658 after optimization. Zero-burial calibration exceeds this value at unit weight (0.666) and improves to 0.673 with model-specific weights. At unit weight, the mean residual RMS is also close to its minimum (Figure S3). The reference profile is stable across CATH resamples (Section S1). Calibration improves prediction across the geometric settings tested (Table S6).

### 3.4 Phenotype Dependence of Zero-Burial Calibration

Although zero-burial calibration consistently improves stability prediction, the contribution of natural amino acid preferences may vary across functional phenotypes. We therefore extended our analysis to the 217 assays in ProteinGym, covering stability, activity, expression, organismal fitness, and binding (Figure 5A and Table S7). All eight models improved on Stability, with the mean Spearman correlation increasing from 0.590 to 0.674. On Binding, all eight models declined, and the mean fell from 0.379 to 0.325. Mean changes were small for the other three phenotypes. Across mutation depths, double mutants showed the largest gain, with the mean Spearman correlation increasing from 0.322 to 0.464. The mean correlation increased only slightly for single mutants and decreased in all three higher-order groups (D3, D4, and D5+). This pattern may reflect differences in phenotype composition across mutation depths. Stability assays accounted for 51 of the 69 assays with double mutants and none of those with three or more substitutions.

**Figure 5:**
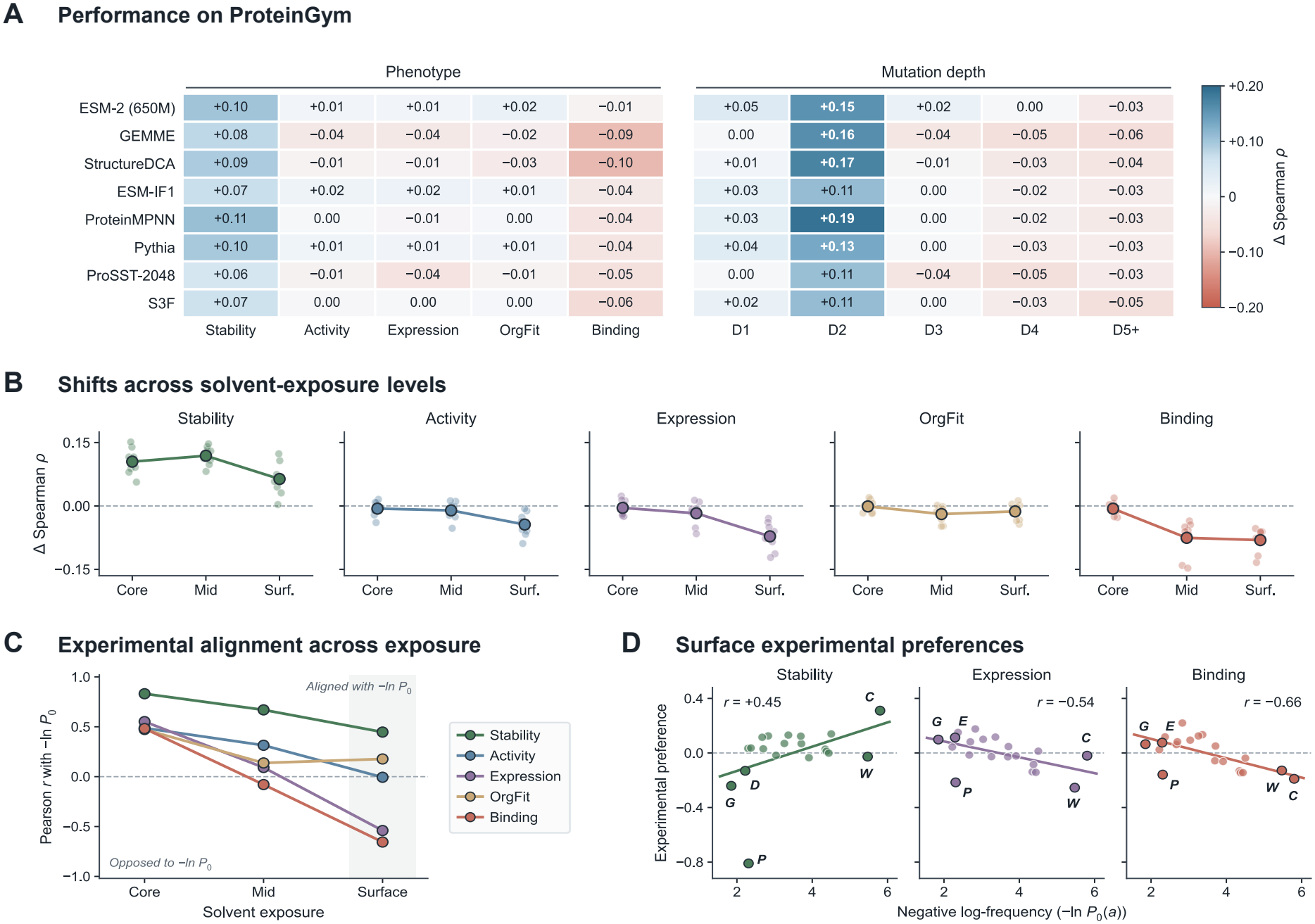
Effects of zero-burial calibration across phenotypes and mutation depths in ProteinGym. (A) Changes in Spearman correlation (Δ*ρ* = *ρ*_calibrated_ *− ρ*_raw_) for the eight core models by phenotype (OrgFit denotes organismal fitness) and mutation depth (D1 to D5+, single to five-or-more substitutions). (B) Changes for single-point variants at core (RSA *<* 0.2), intermediate (0.2 *≤* RSA *<* 0.5), and surface sites (RSA *≥* 0.5), where RSA denotes relative solvent accessibility. Faint points show individual models and lines connect the eight-model means across RSA strata. (C) Pearson correlations between experimental amino acid preferences and *−* ln *P*_0_ for each phenotype and RSA stratum, where *P*_0_ denotes the zero-burial background reference distribution. Preferences were calculated by centering standardized single-point measurements within each site and averaging by mutant amino acid, with positive values indicating more favorable experimental phenotypes. (D) Experimental preferences at surface sites plotted against uncentered *−* ln *P*_0_(*a*) for Stability, Expression, and Binding. Points represent amino acids and lines show linear fits.

To examine how these differences relate to the structural environment of the mutated site, we grouped single-point variants by solvent accessibility (Figure 5B). Calibration improved stability prediction across all three groups, with mean gains of 0.105 at core sites, 0.119 at intermediate sites, and 0.064 at surface sites. For the other four phenotypes, calibration had little effect at core sites. At surface sites, however, all eight models declined on Binding, Expression, and Activity, with mean decreases of 0.081, 0.072, and 0.044, respectively. For Binding, the decline was already apparent at intermediate sites, where the mean correlation fell by 0.075.

Binding showed the largest overall decline, yet the effect varied considerably among the 13 assays (Figure S4A). The mean correlation across models increased in five assays and decreased in eight. The largest gain occurred in SPG1 (Wu16), where 75% of substitution events occurred at core sites. The two assays with no substitutions at core sites, BIM–Mcl1 and GCN4, showed the largest declines. The contrast between stability and binding also extended to other background references. Across the six references, larger gains on Stability generally coincided with larger losses on Binding (Figure S4B).

We next asked whether the experimental measurements themselves showed a similar dependence on solvent exposure. At core sites, amino acid preferences derived from single-point measurements correlated positively with *−* ln *P*_0_ for all five phenotypes, with Pearson correlations ranging from 0.47 to 0.83 (Figure 5C). At surface sites, the correlation remained positive for Stability (*r* = 0.45) but became negative for Expression (*r* = *−*0.54) and Binding (*r* = *−*0.66). At surface sites, cysteine showed a positive mean preference in stability assays and a negative preference in binding assays, whereas glycine showed the opposite pattern (Figure 5D). Tryptophan was among the least favored amino acids in expression assays. These observations suggest that the amino acid preferences that bias stability predictions can carry useful information for predicting expression and binding at protein surfaces.

### 3.5 Alignment of Supervised Stability Training with the Zero-Burial Reference

Self-supervised models learn amino acid preferences from natural proteins. To examine whether the benefits of zero-burial calibration extend to methods developed specifically for stability prediction, we compared 16 self-supervised models, six supervised models, and two biophysical methods on FireProt (HF) (Figure S2B). At unit weight, calibration improved stability prediction for all 16 self-supervised models but reduced performance for five of the six supervised models and both biophysical methods.

Because the models operate on different score scales, we further compared their responses at matched relative correction strengths. Even after post hoc optimization of the correction strength for each model, the maximum Spearman gains ranged from 0.047 to 0.131 for self-supervised models and from 0.000 to 0.010 for supervised models (Table S8). This contrast led us to ask whether training on experimental stability data had already shifted amino acid preferences in the direction of the zero-burial correction.

ProteinMPNN and ESM-IF1 both predict amino acid sequences from protein structures. ThermoMPNN builds on ProteinMPNN to predict changes in folding free energy, whereas ProteinDPO adapts ESM-IF1 through preference optimization using stability measurements. Comparing each supervised model with its pretrained counterpart allowed us to examine whether similar shifts in amino acid preferences emerge in both model families. We scored all possible single substitutions across the 411 protein chains in ThermoMutDB 2.0 (HF) and grouped the score differences by the amino acid introduced. Across the 20 amino acids, the mean shifts correlated strongly with centered *−* ln *P*_0_. The Pearson correlation was 0.963 for ThermoMPNN (Figure 6A) and 0.942 for ProteinDPO (Figure 6B).

**Figure 6:**
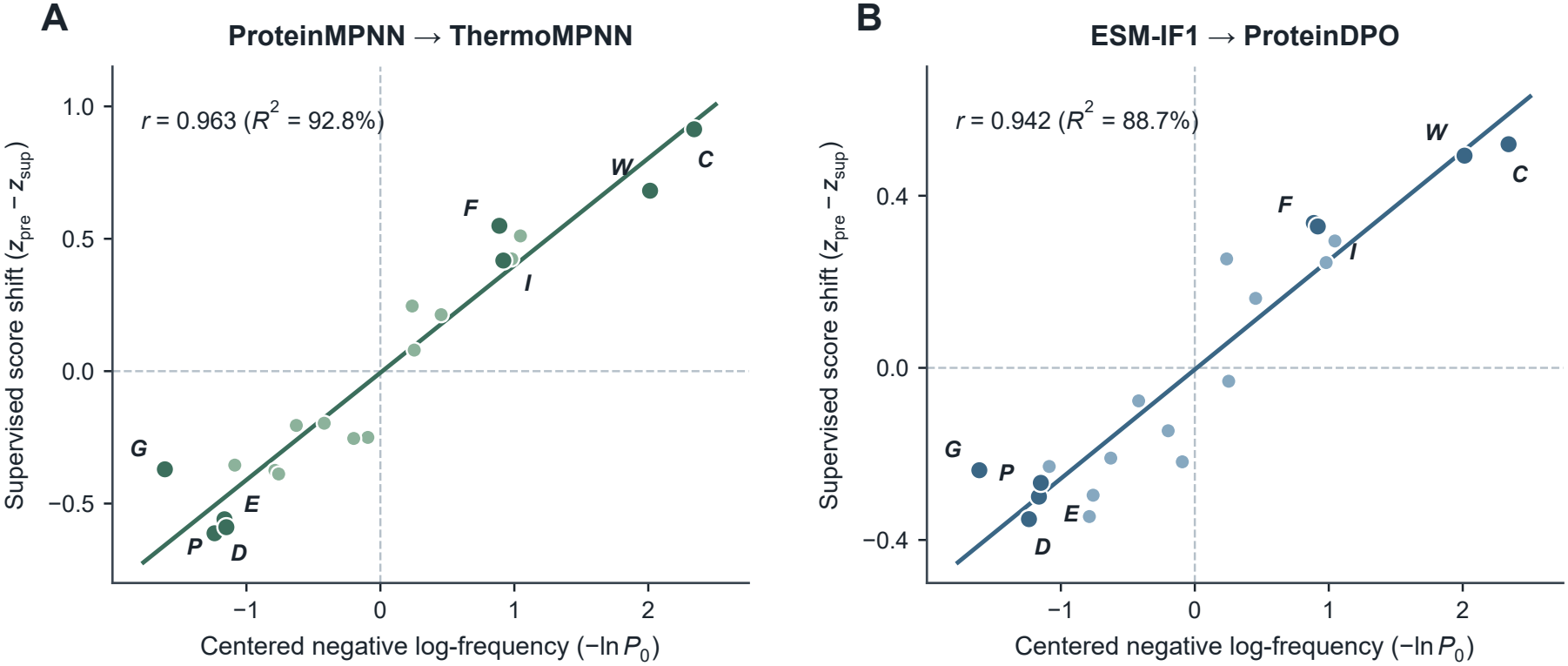
Changes in amino acid preferences after supervised stability training. Mean score shifts are plotted against *−* ln *P*_0_ (mean-centered across the 20 amino acids) for (A) ProteinMPNN and ThermoMPNN and (B) ESM-IF1 and ProteinDPO. Scores for 1,622,638 single substitutions were standardized separately for each model within each of the 411 homology-free ThermoMutDB 2.0 (HF) chains, with higher scores indicating greater destabilization. Each point represents the mean shift *z*_pre_ *− z*_sup_ for one mutant amino acid, averaged first within chains and then equally across chains. A positive shift indicates that the supervised model assigns a lower relative destabilizing effect to substitutions introducing that amino acid. Solid lines show linear fits, dashed lines mark zero on each axis, and Pearson’s *r* and the coefficient of determination (*R*^2^) of the linear fit across the 20 amino acids are indicated.

In both model families, the shifts generally ran counter to the compositional bias observed on MegaScale 238 (Figure 1A). The self-supervised models tended to assign greater destabilizing effects to substitutions introducing tryptophan or cysteine than the experimental measurements indicated. Both supervised models assigned lower relative destabilizing effects to these substitutions than their pretrained counterparts. For substitutions introducing aspartate or glutamate, the self-supervised models tended to underestimate destabilization. Both supervised models assigned higher relative destabilizing scores to these substitutions. Thus, the zero-burial reference derived from protein structures captures a component of the change in amino acid preferences learned from experimental stability data.

## 4 Discussion

A model that faithfully captures natural protein sequences can still produce biased predictions of folding stability because natural amino acid preferences reflect multiple cellular selection pressures beyond structural folding. Experimental measurements of folding free energy and melting temperature isolate folding thermodynamics from most of these cellular pressures. Consequently, natural preferences unrelated to folding act as a shared compositional bias in stability prediction. By contrast, cellular expression and molecular binding retain selection pressures that align with natural amino acid preferences, especially at solvent-exposed sites where polar and abundant residues help maintain solubility and limit nonspecific interactions [35]. The relative contributions of folding stability and molecular recognition [36] may therefore influence how individual binding assays respond to background calibration (Figure S4A). This interpretation is consistent with the overall trade-off between stability and binding prediction across the six reference states (Figure S4B).

Supervised stability training addresses the same mismatch between natural sequence distributions and folding thermodynamics through a different mechanism. Whether a pretrained structure model is adapted by direct regression against folding free energy or by stability-based preference optimization [27, 30], the training objectives do not explicitly account for other cellular selection pressures, allowing amino acid preferences inherited from pretraining to be adjusted toward experimental stability measurements. The compositional shifts observed in both supervised models closely follow the pattern expected from zero-burial calibration (Figure 6). This agreement suggests that adjusting global amino acid preferences is a common component of stability-specific adaptation across different training objectives. At the same time, an explicit zero-burial reference offers practical flexibility that fixed supervised weights lack: it requires no stability labels and can be applied for stability prediction or omitted when targeting expression and binding at solvent-exposed sites.

Viewing background calibration through a statistical reference state also clarifies what zero-burial extrapolation physically represents [11, 12]. Earlier label-free corrections derived from intrinsically disordered regions or single-residue decoder queries were often interpreted as unfolded-state references specific to inverse folding models [15, 16]. However, the fact that a single structural reference transfers directly across sequence language models, evolutionary models, Potts models, and structure-based models indicates that the underlying bias is not tied to a particular structural representation of the unfolded state. Its transferability suggests that the reference captures amino acid preferences shared across natural protein distributions that extend beyond non-local packing constraints. The close agreement with the amino acid offsets independently inferred from experimental stability measurements by Tsuboyama *et al*. further supports this interpretation [9].

Several limitations define the scope of this approach. Zero-burial extrapolation removes the linear dependence on non-local backbone contacts, yet local secondary-structure geometry and sequence neighbors can still influence the extrapolated intercepts [37]. The resulting distribution is therefore an effective statistical reference rather than an experimental unfolded-state chemical potential. In addition, a single global reference assumes that background amino acid preferences are transferable across proteins, although these preferences may vary among organisms and subcellular environments. Moreover, unit-weight calibration follows directly only for unaveraged natural log-probability differences. Models operating on native energy or non-logarithmic scales respond with different effective strengths.

Our findings also suggest new directions for protein modeling and design. For mutation effect prediction, explicitly separating background amino acid preferences from structural compatibility during training could facilitate adaptation to different prediction targets. For generative protein models, incorporating background references into training objectives may enable the modulation of amino acid preferences toward specific design goals rather than simply reproducing natural protein distributions.

## 5 Conclusions

In this study, we identified a shared amino acid compositional bias in stability prediction across distinct modeling paradigms and linked this bias to natural amino acid preferences beyond folding stability. The proposed zero-burial background reference effectively reduces this bias and consistently improves stability ranking and stabilizing variant screening across multiple benchmarks. Notably, a single fixed reference distribution derived from natural protein structures substantially improves the performance of diverse self-supervised models and narrows the gap between some of these models and supervised stability models without additional training or parameter tuning. The close correspondence between the zero-burial reference and the compositional shifts observed in supervised stability models suggests a common direction of adjustment in amino acid preferences. More broadly, the contrasting effects of background calibration across functional phenotypes highlight the target-dependent role of natural amino acid preferences and the importance of aligning protein model scores with specific prediction objectives.

## Data and Software Availability

All protein structure and mutation benchmarks used in this study are publicly available from their original sources: CATH v4.3 (https://www.cathdb.info/), MegaScale [9, 23], FireProtDB [20, 27], ThermoMutDB 2.0 [21], ProteinGym 217 (https://proteingym.org/) [31], and MobiDB [14, 15]. The open-source `bgref` Python package, CATH reference-fitting scripts, domain and chain split lists (including the 411 homology-free ThermoMutDB 2.0 chains), curated benchmark summary tables, and automated result-verification scripts are publicly available at https://github.com/DPmooncake/zero-burial-bgref.

## Supporting Information

Zero-Burial Background Calibration for Protein Stability Prediction Across Modeling Paradigms

### S1 Extended Methods

#### S1.1 Zero-Burial Reference Estimation and Alternative References

The CATH v4.3 S40 set comprised 32,757 domains with 5,170,775 resolved C_*α*_ positions [19]. We grouped soft contact densities from eq 5 of the main text into bins of width 0.25 from 0 to 10, with a separate bin for values of 10 or higher. We fitted the weighted regression to bins with centers *x*_*k*_ *≤* 6 and at least 500 residues. These bins contained 39.8% of all residues.

MMseqs2 clustering at 30% sequence identity yielded 24,391 clusters [38]. We kept each cluster in a single fold during fivefold cross-validation. The resulting reference vectors had a mean pairwise Pearson *r* of 0.9991 and a minimum of 0.9982. Each correlated with the full reference at *r ≥* 0.9994. A random split into two halves gave *r* = 0.9997. We varied one geometric parameter at a time (Table S6).

##### Fixed references

We applied each reference in eq 2 of the main text with *α* = 1. Global frequency used all CATH residues. For MobiDB, we used the amino acid frequencies that Frellsen *et al*. reported for curated disordered regions in `curated-disorder-uniprot` [14, 15]. For the CATH surface references, we calculated frequencies at relative solvent accessibility (RSA) thresholds of 0.5, 0.7, and 0.8, including residues at or above each threshold and adding a pseudocount of 0.5 per amino acid. The RSA analysis covered 5,080,472 residues in 32,755 domains with complete heavy-atom coordinates.

We applied the published single-residue ProteinMPNN distribution (*L* = 1) to all eight models [16]. Figure 4A and Table S3 also include the corresponding ESM-IF1 distribution. Table S3 includes the surface reference at RSA *≥* 0.5.

##### Protein-specific background correction (VRH-Gated)

We used the background correction from VenusREM-Harness [17] with RSA and pLDDT damping and multiple sequence alignment (MSA) logit fusion disabled. For each protein of length *L*, we assembled an *L ×* 20 score matrix and applied log-softmax to each row to obtain log probabilities *M*_*i,a*_.

For ESM-2, Pythia, ProSST-2048, and S3F, we used position-specific log probabilities. We averaged the Pythia-C and Pythia-P outputs before normalization and used fusion-only scores for S3F in the stability comparisons. For ESM-IF1 and ProteinMPNN, we used decoder log probabilities conditioned on the wild-type sequence, averaging ProteinMPNN outputs over eight fixed decoding orders. For StructureDCA and GEMME, we assigned zero to the wild-type amino acid at each position. The remaining entries were *−*Δ*E* without RSA weighting for StructureDCA and the combined evolutionary scores for GEMME.

We averaged probabilities across positions and standardized their logarithms across amino acids:

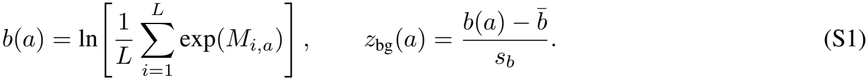

Here 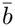 and *s*_*b*_ are the mean and sample standard deviation of the 20 values. We set *z*_bg_(*a*) = 0 when *s*_*b*_ *≤* 10^*−*8^. The gate *g* scales the change in background score summed over the mutated sites *M*:

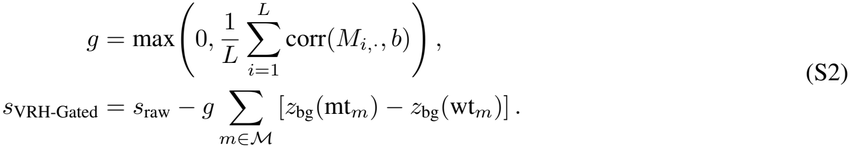

The correlation is Pearson’s *r*, and higher scores indicate greater compatibility. For StructureDCA, we set *g* = 0 if the MSA contained fewer than two sequences.

#### S1.2 Model Selection and Scoring

Tables S1 and S2 detail the protocols in Sections 2.3 and 2.4 of the main text. We excluded MegaScale 238 from the supervised comparison.

For Pythia, ProSST-2048, and S3F, we summed single-site log-probability differences for multiple substitutions. We generated the eight ProteinMPNN decoding orders with random seed 2026. On MegaScale 238, we ran GEMME on the supplied alignments and used the precomputed StructureDCA scores from Tsishyn *et al*. [23]. For both methods on the two external stability benchmarks, we retrieved UniRef alignments through the ColabFold MMseqs2 service [38, 39] and retained up to 20,000 sequences per query.

##### ProteinGym Stability

Of 95 official ProteinGym entries, 33 reported length-averaged or scale-compressed scores and three reported *z*-scored ensemble outputs. We excluded these entries and selected 26 non-redundant family representatives from the remaining 59. We scored ProteinMPNN, Pythia, StructureDCA, and ESM-IF1 locally using the protocols in Table S1, bringing the panel to 30 models across 66 assays (Figure S2A).

##### FireProt (HF)

We evaluated eight additional self-supervised models alongside the eight core models in Table S1 (Figure S2B). For MSA Transformer [40], we filtered each alignment to at most 384 sequences with HHfilter and computed masked-marginal log-probability differences using `esm_msa1b_t12_100M_UR50S`. For SaProt (650M) [41], we computed structure-aware masked-marginal log-probability differences using `SaProt_650M_AF2` and Foldseek 3Di tokens without pLDDT masking on the experimental FireProt (HF) structures. MIF-ST (`mifst`) [42] and ESM3-open (1.4B, `biohub/esm3-sm-open-v1`) [43] used structure-conditioned masked marginals.

For EVmutation [44], we fitted a Potts model with `plmc using -le 16.0 -lh 0.01 -m 100 -t 0.2` and scored substitutions by *−*Δ*E*. RSALOR weighted alignment log-odds ratios by relative solvent accessibility [45]. For PottsMPNN [46], we computed full-sequence energy differences with `pottsmpnn_20.pt` and 48 neighbors. For PoET-2 [47], we averaged autoregressive full-sequence log-probability differences across 15 alignment prompts using `poet-2.ckpt` in inverse-folding mode.

The six supervised models comprised the four in Table S1, RaSP, and IFUM. For RaSP [48], we used the cavity model and took the median of ten downstream predictions after the inverse Fermi transformation. IFUM combined ESM-IF1 structural features with ProtT5-XL sequence features to predict the change in unfolding free energy using the IEFFEUM checkpoint `params.pth` [49]. We ran FoldX `RepairPDB` followed by one `BuildModel` run [50] and used the official `ddgun_3d` implementation of DDGun3D [51]. For these eight methods, we applied eq 2 of the main text at *α* = 1 on each method’s native score scale.

##### Scale-matched calibration

We rescaled the background correction for each of the 24 methods in Figure S2B as follows.

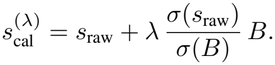

For destabilization-oriented scores, *B* = ln[*P*_0_(mt)/*P*_0_(wt)]. The relative correction strength *λ* is the ratio of the standard deviation of the applied correction to that of the raw scores. We calculated both standard deviations across the 2,578 FireProt (HF) variants and evaluated the change in pooled Spearman’s *ρ* as *λ* varied from 0 to 1 in steps of 0.025.

#### S1.3 Dataset Curation, Homology Filtering, and Residue Burial

MegaScale 238 follows the curation of Tsishyn *et al*. [9, 23], which removes *de novo* designed proteins and domains with shallow MSAs (fewer than 100 unique sequences) from the 412 domains in the MegaScale archive, retaining 238 natural domains (240,290 single and 139,161 multiple mutants). We mapped FireProt (HF) and ThermoMutDB 2.0 (HF) variants to experimental structures by chain identifier and residue number, verified the wild-type amino acid, and oriented scores toward destabilization. We used only the reported mutation direction.

##### Sequence identity

For ThermoMutDB 2.0 (HF), we assembled a combined MegaScale wild-type domain library of 2,596 unique sequences uniting the ThermoMPNN splits, Stability Oracle `cDNA117K`, MegaScale 238, and all saturation-mutagenesis wild-type domains (*≥* 10 variants) in MegaScale Dataset 1 (with flanking linkers stripped). We screened the 472 mapped ThermoMutDB 2.0 chains against this library using MMseqs2 (`easy-search` with `--min-seq-id 0.25 -s 7.5 -e 1e-3` and default coverage and target-limit settings, i.e., no minimum coverage threshold) and excluded all 61 chains with hits [38]. This filter retained 411 chains (401 PDB entries) with 8,169 records, comprising 3,828 single and 834 multiple mutants for ΔΔ*G* and 2,937 single and 570 multiple mutants for Δ*T*_m_. For FireProt (HF), we retained the published homology-free benchmark (89 PDB chains, 2,578 single mutants) used in prior supervised stability evaluations without additional filtering against this library [27].

For the low-homology control against CATH v4.3 (Figure S1B), we searched all benchmark chains against the CATH v4.3 S40 reference set with MMseqs2 (`easy-search` with `-s 7.5 -e 1000 --max-seqs 500`) and retained chains with less than 30% global sequence identity to CATH. For each hit, we multiplied the local percent identity by the alignment length, divided by the full query chain length, and capped the result at 100%. We used the maximum over all hits for each query. This filter retained 13 domains (13 sequence clusters) in MegaScale 238, 4 PDB chains (576 single mutants) in FireProt (HF), and, upon intersection with ThermoMutDB 2.0 (HF), 43 chains (43 PDB entries, 1,082 variants).

##### Residue burial

We calculated solvent-accessible surface areas on wild-type AlphaFold structures for MegaScale 238 and ProteinGym and on experimental structures for CATH. We used the Biopython implementation of the Shrake–Rupley algorithm with a 1.4 Å probe and 100 points per sphere [33, 52]. We divided each area by the residue-specific maximum from Tien *et al*. [34] and clipped RSA to [0, 1]. We classified sites as core for RSA *<* 0.2, intermediate for 0.2 *≤* RSA *<* 0.5, and surface for RSA *≥* 0.5.

#### S1.4 Evaluation and Statistical Analysis

##### Aggregation

For MegaScale 238, we weighted each domain’s Spearman *ρ* and Pearson *r* by the inverse size of its CD-HIT cluster at 80% sequence identity [32]. The full and single-mutant analyses covered 154 clusters. The multiple-mutant analysis covered 131 domains in 104 clusters.

We pooled FireProt (HF) variants and calculated ThermoMutDB 2.0 (HF) metrics separately for the four combinations of mutation depth and experimental target. We weighted the four estimates by sample size. For within-protein analyses, we averaged Spearman correlations over groups with at least five variants. Groups comprised individual chains for FireProt (HF), yielding 56 eligible chains, and protein–split pairs for ThermoMutDB 2.0 (HF), yielding 301 eligible groups. For ProteinGym 217, we averaged correlations first by UniProt entry within each phenotype, then across entries and across phenotypes.

##### Screening

We classified variants as stabilizing if ΔΔ*G*_destab_ *<* 0 or Δ*T*_m_ *>* 0. We calculated the area under the receiver operating characteristic curve (AUROC) and the fraction of stabilizing variants among the top 5–30% of predictions. We pooled variants for MegaScale 238 and FireProt (HF) and used split-size weights for ThermoMutDB 2.0 (HF). Table S4 reports the hit rate at 10%.

##### Uncertainty

We used paired percentile bootstraps for 95% confidence intervals on changes in performance. We drew 4,000 bootstrap samples of sequence clusters for MegaScale 238 (seed 42), PDB entries for FireProt (HF) and ThermoMutDB 2.0 (HF) (seed 20261124), and UniProt entries for the 30-model ProteinGym Stability panel.

##### Amino acid compositional bias

For MegaScale 238 single mutants, we standardized destabilization scores and experimental measurements separately within each domain with at least ten single mutants to obtain *s*_*z*_ and *y*_*z*_. Let *S*_*g,a*_ contain the substitutions to amino acid *a* in domain *g*, and let *G*_*a*_ contain the domains with at least one such substitution. We calculated the mean residual and its root-mean-square (RMS) magnitude across amino acids as

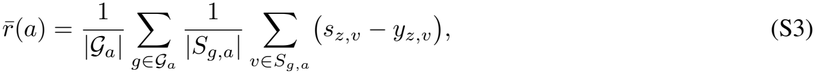

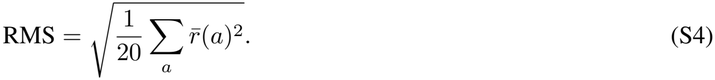

We compared centered *−* ln *P*_0_ with the offsets reported by Tsuboyama *et al*. [9] across the 19 non-cysteine amino acids in Table S3.

##### Supervised-model compositional shifts

We compared ThermoMPNN and ProteinDPO with their respective pretrained models, ProteinMPNN and ESM-IF1. We scored all 1,622,638 single amino acid substitutions across the 411 ThermoMutDB 2.0 (HF) chains. With scores standardized per model and chain, the mean shift was

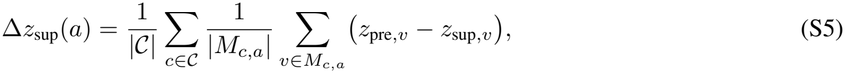

where *M*_*c,a*_ contains substitutions to *a* in chain *c* and *C* spans all 411 chains. We compared these 20-amino-acid shifts with centered *−* ln *P*_0_(*a*) using Pearson *r* and *R*^2^ = *r*^2^. Evaluating the full 472-chain set (1,714,142 substitutions) yielded nearly identical shift vectors (*r >* 0.9997 for both pairs).

##### Experimental amino acid preferences

On ProteinGym single-mutant assays, we standardized experimental fitness scores within each assay to obtain *y*_*z*_ and centered them at each mutated site *i* over its observed substitutions *O*_*i*_:

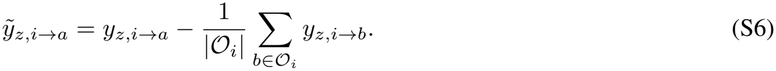

For each phenotype and RSA stratum, we correlated amino acid means with *−* ln *P*_0_(*a*).

##### Reference weights

We scanned *α* from 0 to 2 in steps of 0.05 for Figure S3 and from 0 to 3.5 in steps of 0.1 for Table S5. For each model and reference, we selected the grid value that maximized cluster-weighted Spearman *ρ* on MegaScale 238.

### S2 Supplementary Figures

**Figure S1:**
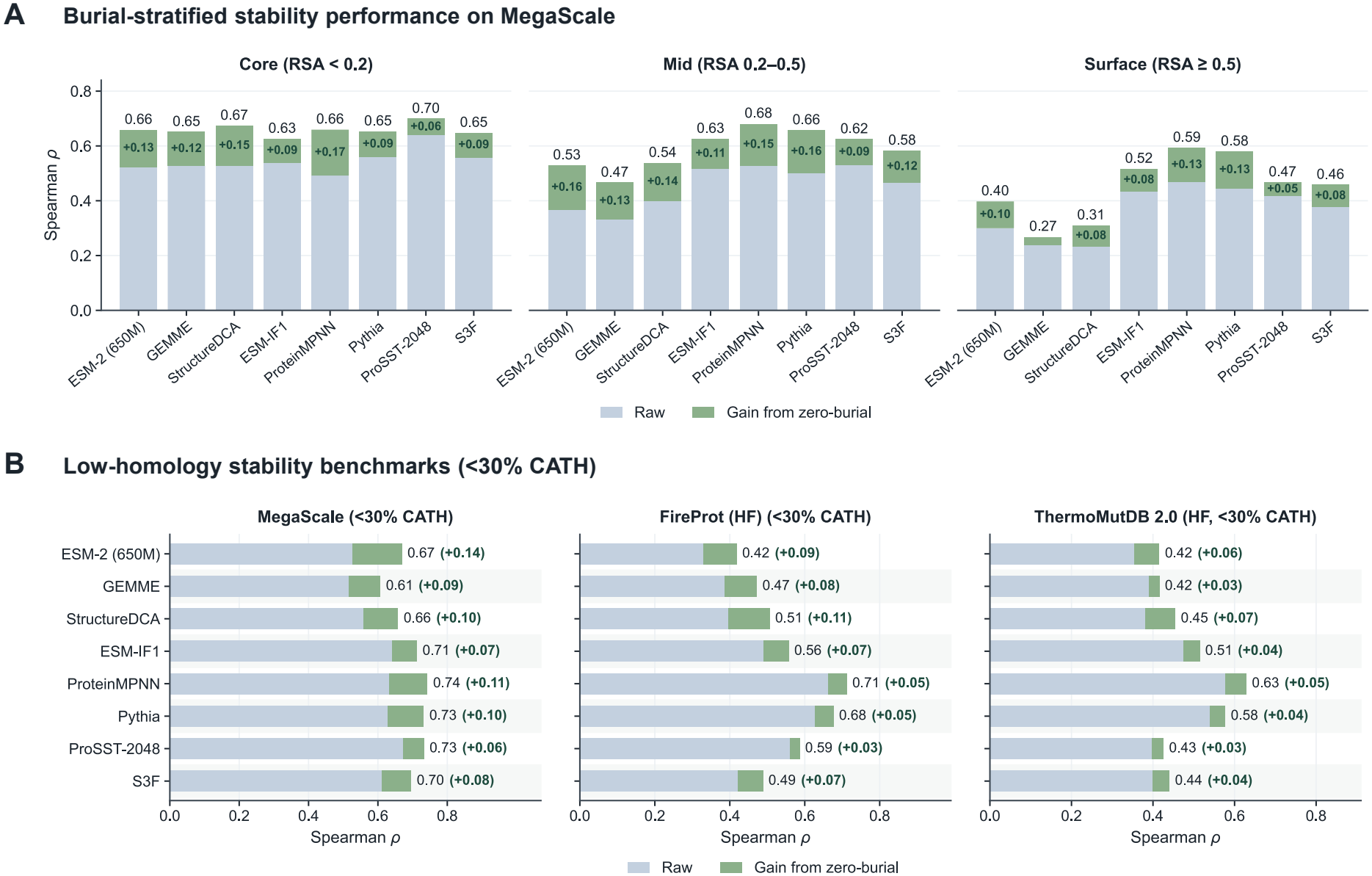
Stability prediction by residue burial and sequence identity to CATH. (A) Cluster-weighted Spearman *ρ* for MegaScale 238 single mutants grouped by relative solvent accessibility (RSA) at the mutated site: core (RSA *<* 0.2), intermediate (0.2 *≤* RSA *<* 0.5), and surface (RSA *≥* 0.5). (B) Stability predictions for proteins sharing less than 30% global sequence identity with the CATH v4.3 reference set on MegaScale 238, homology-free (HF) FireProt, and ThermoMutDB 2.0 (HF). In both panels, blue-gray bars show raw correlations and green segments show calibration gains; values above bars (A) or beside bars (B) report calibrated *ρ* together with the corresponding gains (Δ*ρ*).

**Figure S2:**
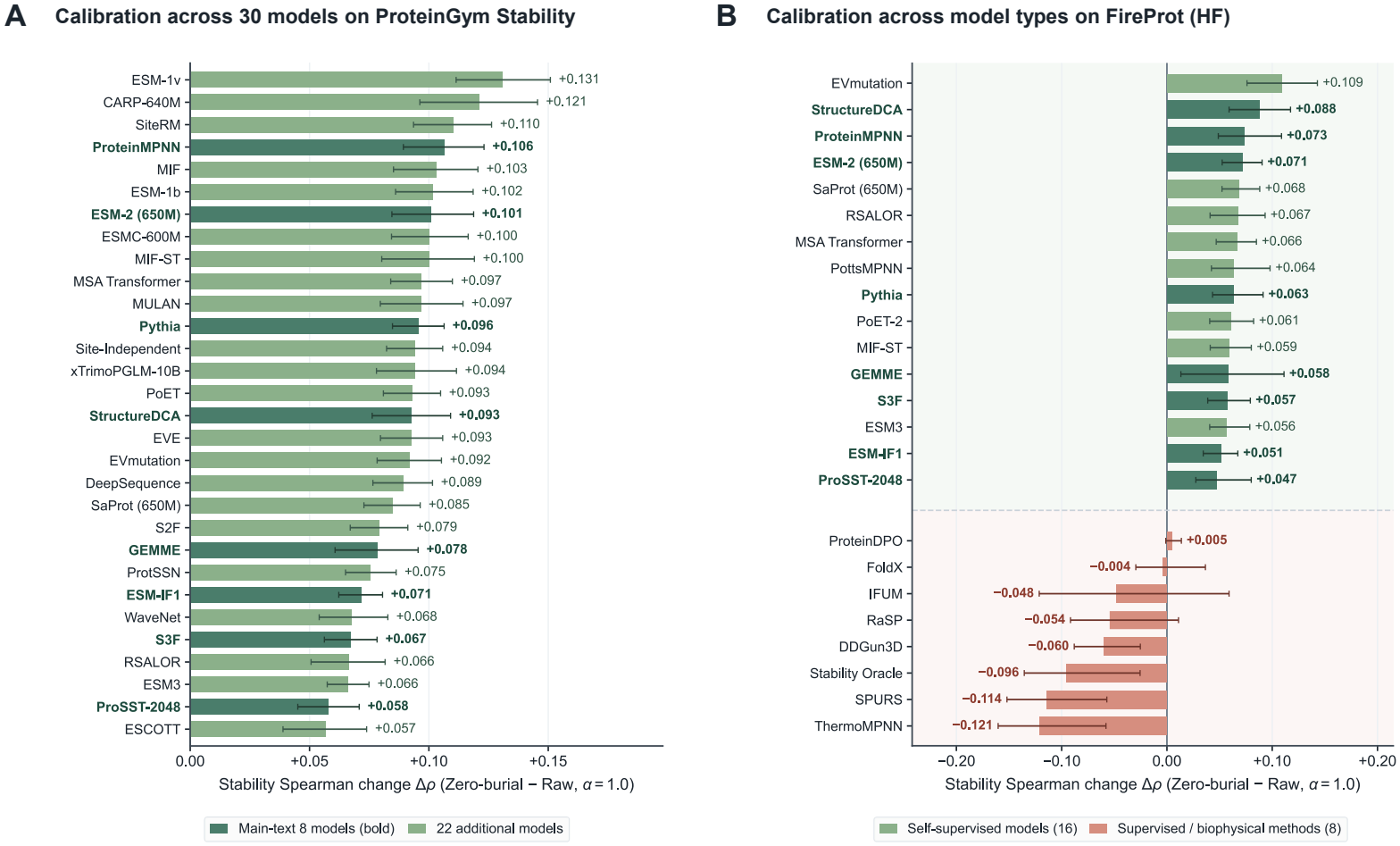
Changes in Spearman *ρ* after zero-burial calibration (Δ*ρ* = *ρ*_calibrated_ *− ρ*_raw_, *α* = 1). (A) Thirty self-supervised models evaluated across 66 ProteinGym Stability assays. (B) Sixteen self-supervised models, six supervised models, and two biophysical methods evaluated on FireProt (HF); green bars indicate self-supervised models and orange bars indicate supervised or biophysical methods. Bold labels identify the eight core models. Error bars show 95% paired bootstrap confidence intervals over UniProt entries in A and PDB entries in B.

**Figure S3:**
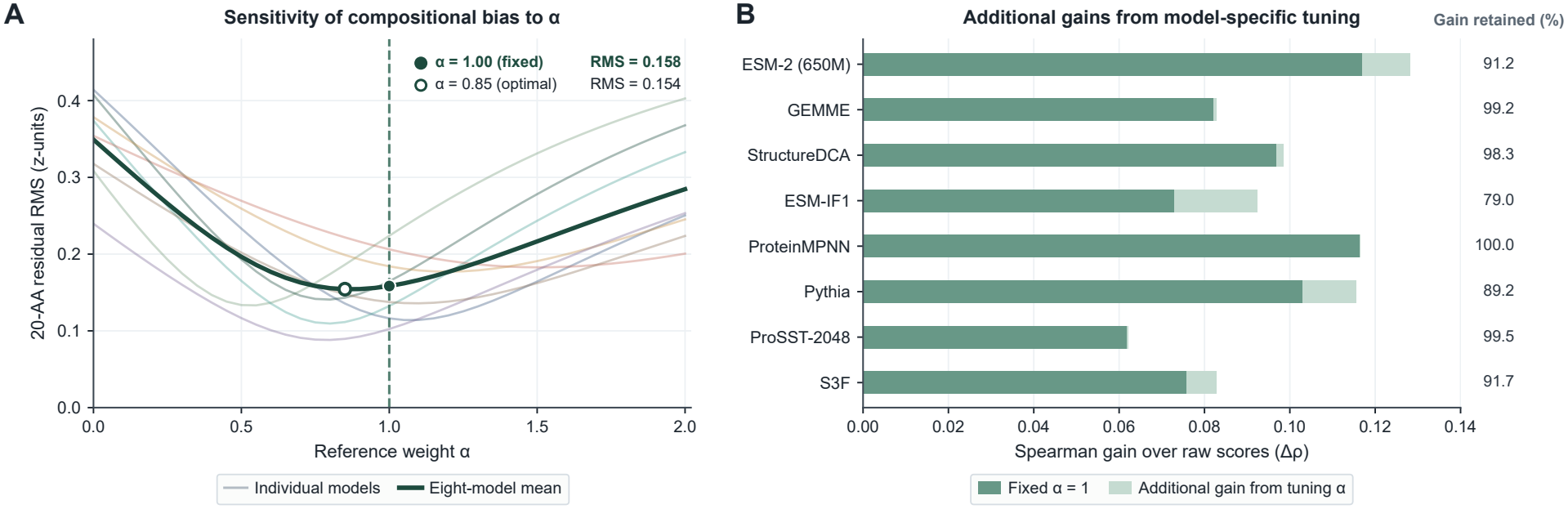
Sensitivity to the background calibration weight *α* on MegaScale 238. (A) Root-mean-square (RMS) magnitude of the 20 amino acid residuals (in standardized units) for each model. The thick curve shows the eight-model mean. The filled and open circles mark the mean at the default unit weight (*α* = 1) and its post hoc grid minimum, respectively. (B) Gains in Spearman *ρ* over raw scores at *α* = 1 and additional gains from post hoc model-specific optimization of *α*. Percentages show the fraction of the maximum gain retained at *α* = 1. Both panels scan *α* from 0 to 2 in steps of 0.05.

**Figure S4:**
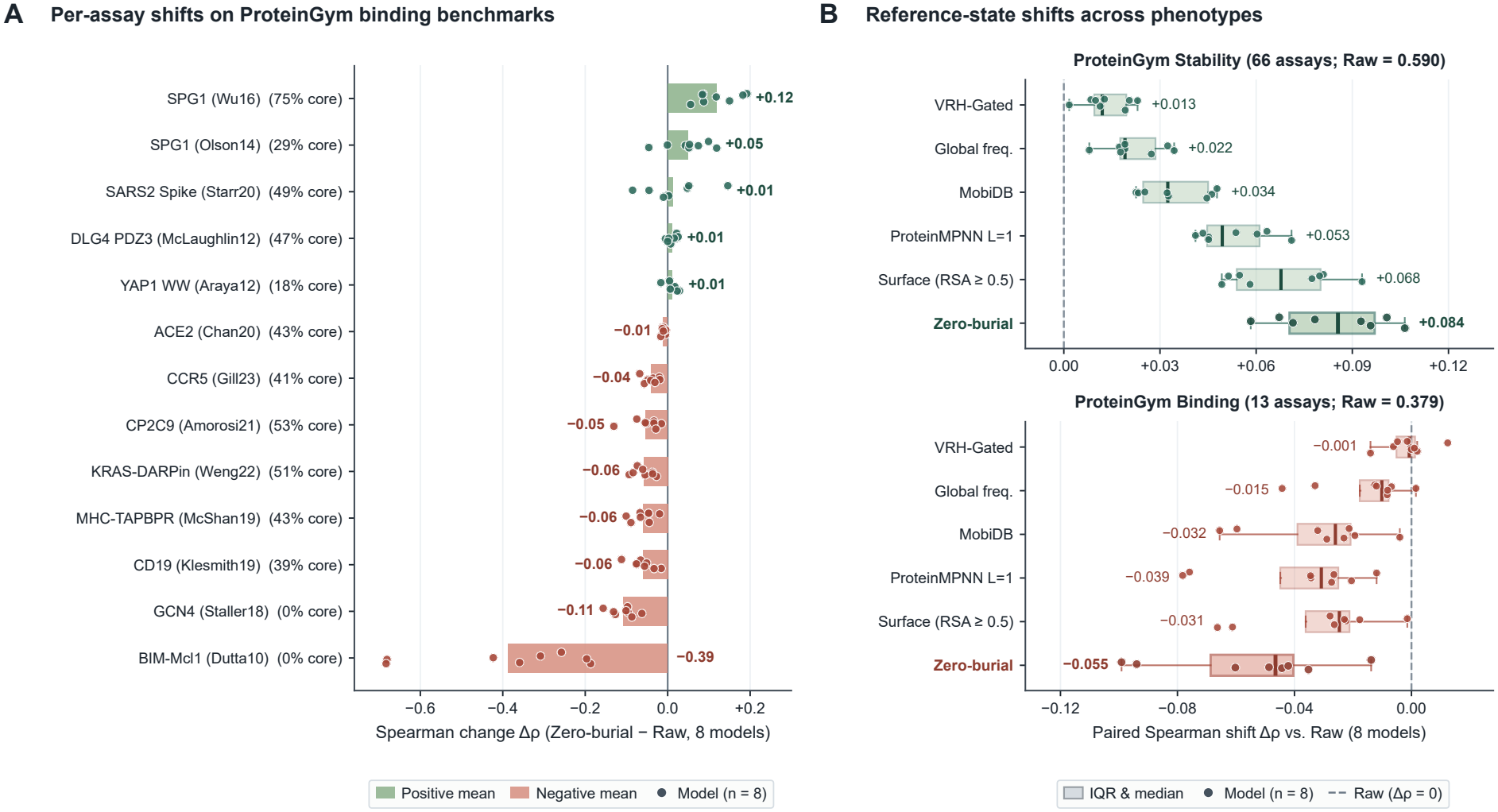
Changes in Spearman *ρ* relative to raw scores on ProteinGym Binding and Stability. (A) The 13 Binding assays are ordered by the mean change after zero-burial calibration. Correlations use all variants in each assay. Bars show eight-model means. Percentages indicate the share of individual substitution events across all variants occurring at core sites (relative solvent accessibility, RSA *<* 0.2). (B) Six background corrections evaluated on 66 Stability and 13 Binding assays, comparing Global freq. (global CATH frequencies), MobiDB, transferred single-residue (*L* = 1) ProteinMPNN, direct CATH Surface (RSA *≥* 0.5), VRH-Gated (gated background correction from VenusREM-Harness), and Zero-burial. Boxes span the interquartile range (IQR), vertical lines mark medians, and whiskers extend to the most extreme values within 1.5 IQRs of the quartiles. Numbers give the mean change across the eight models. Points in both panels represent individual models.

### S3 Supplementary Tables

**Table S1:** Protein Models and Scoring Protocols.

| Model | Paradigm | Implementation | Mutation score |
|---|---|---|---|
| *Core self-supervised models* |  |  |  |
| ESM-2 (650M) | Sequence language model | esm2_t33_650M_UR50D | Masked-marginal Δ ln *P* summed across sites |
| GEMME | Evolutionary model | Official release | Combined epistatic and independent score |
| StructureDCA | Potts model | Official release | Contact-regularized Δ*E* without RSA reweighting |
| ESM-IF1 | Inverse folding | esm_if1_gvp4_t16_142M_UR50 | Autoregressive full-sequence Δ ln *P* |
| ProteinMPNN | Inverse folding | v_48_020.pt | Full-sequence Δ ln *P* averaged over eight decoding orders |
| Pythia | Local graph model | pythia-c.pt and pythia-p.pt | Equal-weight masked-marginal Δ ln *P* |
| ProSST-2048 | Multimodal model | AE.pt and 2048.joblib | Masked-marginal Δ ln *P* with structure tokens |
| S3F | Multimodal model | s3f.pth<sup>a</sup> | Fusion-based Δ ln *P* |
| *MegaScale-supervised stability models* |  |  |  |
| ThermoMPNN | Stability prediction | MegaScale weights | Single-point ΔΔ*G* summed for multi-point variants |
| SPURS | Stability prediction | SPURS and SPURS-multi | Additive single-point scores or direct multi-point predictions |
| Stability Oracle | Stability prediction | cDNA117K | Single-point ΔΔ*G* summed for multi-point variants |
| ProteinDPO | Stability prediction | MegaScale weights | Autoregressive full-sequence Δ ln *P* |

<sup>a</sup> S3F used fusion-only scores on all three stability benchmarks. On ProteinGym, S3F used ESM-2 at sites with a predicted local distance difference test score (pLDDT) below 70. Δ ln *P* denotes the natural log-probability difference between mutant and wild-type sequences, Δ*E* denotes the Potts energy difference, and RSA denotes relative solvent accessibility.

**Table S2:** Benchmark Datasets.

| Benchmark | Target | Scope | Mutation depth | Records | Aggregation |
|---|---|---|---|---|---|
| MegaScale 238 | ΔΔ*G* | 238 domains | Single, multi | 379,451 | Cluster-weighted |
| FireProt (HF) | ΔΔ*G* | 89 PDB chains | Single | 2,578 | Pooled |
| ThermoMutDB 2.0 (HF) | ΔΔ*G*, Δ*T*<sub>m</sub> | 411 PDB chains | Single, multi | 8,169 | Split-weighted |
| ProteinGym 217 | Five phenotypes | 217 assays | Single, multi | 2,465,767 | UniProt macro-average |

HF denotes homology-free and PDB denotes Protein Data Bank. Aggregation applies to correlations: cluster-weighted weights within-domain correlations inversely by CD-HIT 80% cluster size; split-weighted computes correlations within each of the four ΔΔ*G*/Δ*T*<sub>m</sub> single/multi splits and weights by record count; UniProt macro-average averages assay correlations within UniProt entries and then equally across entries within each phenotype. MegaScale 238 contains 240,290 single and 139,161 multiple mutants in 154 sequence clusters. ThermoMutDB 2.0 (HF) excludes 61 chains matching the MegaScale wild-type domain library at 25% sequence identity and contains 3,828 single and 834 multiple mutants with changes in folding free energy (ΔΔ*G*) and 2,937 single and 570 multiple mutants with changes in melting temperature (Δ*T*<sub>m</sub>).

**Table S3:** Amino Acid Reference Distributions and Offsets.

|  | Reference distributions |  |  |  |  |  | Amino acid offsets |  |
| AA | *P*<sub>Global</sub> | *P*<sub>MobiDB</sub> | *P*<sub>MPNN,*L*=1</sub> | *P*<sub>IF1,*L*=1</sub> | *P*<sub>Surface</sub> | *P*<sub>0</sub> | Centered − ln *P*<sub>0</sub> | Tsuboyama *et al.* |
|---|---|---|---|---|---|---|---|---|
| A | 0.082 | 0.069 | 0.117 | 0.093 | 0.066 | 0.059 | −0.627 | −0.610 |
| R | 0.052 | 0.067 | 0.059 | 0.019 | 0.075 | 0.038 | −0.199 | −0.222 |
| N | 0.042 | 0.040 | 0.048 | 0.037 | 0.056 | 0.067 | −0.759 | −0.383 |
| D | 0.058 | 0.059 | 0.056 | 0.042 | 0.081 | 0.109 | −1.238 | −0.885 |
| C | 0.013 | 0.032 | 0.011 | 0.012 | 0.004 | 0.003 | +2.342 | — |
| Q | 0.037 | 0.048 | 0.052 | 0.016 | 0.049 | 0.035 | −0.093 | −0.242 |
| E | 0.068 | 0.090 | 0.097 | 0.037 | 0.112 | 0.101 | −1.164 | −1.088 |
| G | 0.071 | 0.065 | 0.129 | 0.430 | 0.079 | 0.157 | −1.609 | −0.726 |
| H | 0.023 | 0.010 | 0.037 | 0.026 | 0.025 | 0.024 | +0.253 | +0.596 |
| I | 0.059 | 0.041 | 0.024 | 0.013 | 0.023 | 0.013 | +0.918 | +0.671 |
| L | 0.096 | 0.079 | 0.037 | 0.017 | 0.047 | 0.025 | +0.238 | +0.154 |
| K | 0.057 | 0.078 | 0.049 | 0.020 | 0.114 | 0.069 | −0.787 | −0.856 |
| M | 0.022 | 0.019 | 0.014 | 0.005 | 0.012 | 0.011 | +1.046 | +1.194 |
| F | 0.041 | 0.023 | 0.019 | 0.012 | 0.020 | 0.013 | +0.888 | +1.123 |
| P | 0.044 | 0.077 | 0.027 | 0.034 | 0.074 | 0.099 | −1.150 | −0.680 |
| S | 0.060 | 0.079 | 0.095 | 0.111 | 0.058 | 0.093 | −1.087 | −0.639 |
| T | 0.054 | 0.057 | 0.057 | 0.035 | 0.047 | 0.048 | −0.419 | −0.433 |
| W | 0.014 | 0.003 | 0.010 | 0.006 | 0.007 | 0.004 | +2.013 | +2.101 |
| Y | 0.035 | 0.015 | 0.028 | 0.011 | 0.021 | 0.012 | +0.981 | +0.947 |
| V | 0.072 | 0.048 | 0.034 | 0.026 | 0.030 | 0.020 | +0.454 | −0.022 |

AA denotes the one-letter amino acid code; “—” indicates that cysteine was not reported in Tsuboyama *et al.* [9]. Reference distributions are dimensionless probabilities summing to 1: *P*<sub>Global</sub> and *P*<sub>MobiDB</sub> give amino acid frequencies in CATH and disordered regions from MobiDB, respectively; *P*<sub>MPNN,*L*=1</sub> and *P*<sub>IF1,*L*=1</sub> are the single-residue (*L* = 1) ProteinMPNN and ESM-IF1 references [16]; *P*<sub>Surface</sub> uses CATH residues with relative solvent accessibility RSA ≥ 0.5; and *P*<sub>0</sub> is the zero-burial reference. Both offset columns are in dimensionless natural-log units: − ln *P*<sub>0</sub> is mean-centered over all 20 amino acids, and the published base-2 log offsets from Tsuboyama *et al.* were negated, multiplied by ln 2, and mean-centered over the 19 non-cysteine amino acids.

**Table S4:** Stability Prediction and Screening Performance.

|  | Spearman *ρ* |  |  | Pearson *r* |  | AUROC |  | Hit@10% (%) |  |
| Model | Raw | ZB | Δ*ρ* [95% CI] | Raw | ZB | Raw | ZB | Raw | ZB |
|---|---|---|---|---|---|---|---|---|---|
| *MegaScale 238* |  |  |  |  |  |  |  |  |  |
| ESM-2 (650M) | 0.497 | **0.614** | +0.117 [0.101, 0.133] | 0.506 | **0.619** | 0.732 | **0.770** | 38.2 | **42.8** |
| GEMME | 0.512 | **0.594** | +0.082 [0.069, 0.095] | 0.519 | **0.604** | 0.738 | **0.767** | 37.2 | **40.2** |
| StructureDCA | 0.539 | **0.636** | +0.097 [0.087, 0.107] | 0.545 | **0.641** | 0.753 | **0.786** | 40.9 | **45.8** |
| ESM-IF1 | 0.620 | **0.693** | +0.073 [0.067, 0.079] | 0.623 | **0.692** | 0.789 | **0.820** | 47.9 | **54.1** |
| ProteinMPNN | 0.612 | **0.729** | +0.116 [0.105, 0.129] | 0.603 | **0.723** | 0.813 | **0.858** | 51.7 | **58.3** |
| Pythia | 0.610 | **0.713** | +0.103 [0.096, 0.111] | 0.611 | **0.702** | 0.804 | **0.850** | 50.2 | **57.8** |
| ProSST-2048 | 0.633 | **0.695** | +0.062 [0.053, 0.070] | 0.646 | **0.698** | 0.803 | **0.827** | 48.3 | **51.4** |
| S3F | 0.579 | **0.655** | +0.076 [0.067, 0.085] | 0.584 | **0.650** | 0.766 | **0.796** | 45.1 | **49.9** |
| *Mean* | 0.575 | **0.666** | +0.091 | 0.580 | **0.666** | 0.775 | **0.809** | 44.9 | **50.0** |
| *FireProt (HF)* |  |  |  |  |  |  |  |  |  |
| ESM-2 (650M) | 0.299 | **0.370** | +0.071 [0.052, 0.090] | 0.305 | **0.387** | 0.595 | **0.626** | 44.2 | **53.1** |
| GEMME | 0.369 | **0.427** | +0.058 [0.013, 0.111] | 0.355 | **0.458** | 0.615 | **0.641** | **43.4** | 41.9 |
| StructureDCA | 0.380 | **0.468** | +0.088 [0.059, 0.117] | 0.368 | **0.461** | 0.626 | **0.667** | 48.8 | **53.9** |
| ESM-IF1 | 0.481 | **0.532** | +0.051 [0.034, 0.067] | 0.473 | **0.530** | 0.696 | **0.719** | 51.2 | **53.1** |
| ProteinMPNN | 0.572 | **0.645** | +0.073 [0.049, 0.109] | 0.529 | **0.612** | 0.771 | **0.804** | 57.8 | **65.5** |
| Pythia | 0.560 | **0.623** | +0.063 [0.043, 0.091] | 0.574 | **0.634** | 0.765 | **0.793** | 51.6 | **57.8** |
| ProSST-2048 | 0.448 | **0.495** | +0.047 [0.028, 0.080] | 0.496 | **0.546** | 0.664 | **0.688** | 46.1 | **46.9** |
| S3F | 0.398 | **0.455** | +0.057 [0.039, 0.079] | 0.428 | **0.487** | 0.643 | **0.668** | 49.6 | **53.5** |
| *Mean* | 0.438 | **0.502** | +0.064 | 0.441 | **0.515** | 0.672 | **0.701** | 49.1 | **53.2** |
| *ThermoMutDB 2.0 (HF)* |  |  |  |  |  |  |  |  |  |
| ESM-2 (650M) | 0.295 | **0.347** | +0.052 [0.039, 0.066] | 0.252 | **0.309** | 0.619 | **0.643** | 51.0 | **56.1** |
| GEMME | 0.348 | **0.381** | +0.033 [0.002, 0.068] | 0.265 | **0.336** | 0.638 | **0.654** | **53.7** | 52.0 |
| StructureDCA | 0.376 | **0.436** | +0.060 [0.043, 0.078] | 0.324 | **0.386** | 0.657 | **0.688** | 58.3 | **61.4** |
| ESM-IF1 | 0.427 | **0.466** | +0.039 [0.027, 0.050] | 0.371 | **0.411** | 0.691 | **0.710** | 58.6 | **62.3** |
| ProteinMPNN | 0.477 | **0.531** | +0.054 [0.035, 0.074] | 0.392 | **0.451** | 0.732 | **0.759** | 63.4 | **68.9** |
| Pythia | 0.486 | **0.533** | +0.047 [0.031, 0.063] | 0.425 | **0.471** | 0.740 | **0.764** | 61.1 | **67.2** |
| ProSST-2048 | 0.256 | **0.292** | +0.036 [0.020, 0.053] | 0.188 | **0.232** | 0.602 | **0.620** | 54.1 | **54.8** |
| S3F | 0.289 | **0.329** | +0.040 [0.029, 0.053] | 0.251 | **0.293** | 0.614 | **0.633** | 54.7 | **59.6** |
| *Mean* | 0.369 | **0.414** | +0.045 | 0.309 | **0.361** | 0.662 | **0.684** | 56.9 | **60.3** |

Raw and ZB denote scores before and after unit-weight zero-burial calibration. For each model, the 95% confidence interval (CI) for Δ*ρ* (ZB minus Raw) uses 4,000 paired bootstrap samples of sequence clusters for MegaScale 238 or PDB entries for the other benchmarks. AUROC is the area under the receiver operating characteristic curve. Hit@10% is the percentage of experimentally stabilizing variants (ΔΔ*G*<sub>destab</sub> < 0 or Δ*T*<sub>m</sub> > 0) among the top 10% of predictions. Bold indicates the higher value in each pair. In within-protein evaluations (*n* ≥ 5), eight-model mean Spearman *ρ* increases from 0.334 to 0.385 on FireProt (HF) (56 chains, 8/8 improved) and from 0.265 to 0.289 on ThermoMutDB 2.0 (HF) (301 protein–split groups, 8/8 improved); evaluated separately on ThermoMutDB 2.0 (HF), mean Spearman *ρ* increases from 0.365 to 0.417 for ΔΔ*G* and from 0.375 to 0.411 for Δ*T*<sub>m</sub>.

**Table S5:** Effects of Reference Weight Optimization on MegaScale 238.

|  | Mean Spearman *ρ* |  |  |
| Reference | Fixed *α* = 1 | Optimized *α*<sup>\*</sup> | Gain from tuning |
|---|---|---|---|
| Global frequency | 0.598 | 0.602 | +0.004 |
| MobiDB | 0.614 | 0.617 | +0.002 |
| ProteinMPNN *L* = 1 | 0.632 | 0.641 | +0.009 |
| CATH Surface (RSA ≥ 0.5) | 0.650 | 0.658 | +0.008 |
| CATH Surface (RSA ≥ 0.7) | 0.650 | 0.658 | +0.008 |
| CATH Surface (RSA ≥ 0.8) | 0.641 | 0.647 | +0.007 |
| Zero-burial | **0.666** | **0.673** | +0.007 |

Values are cluster-weighted Spearman correlations averaged over eight models, where *α* is the background calibration weight. For each model and reference, *α*<sup>\*</sup> maximized *ρ* over a post hoc grid from 0 to 3.5 in steps of 0.1. ProteinMPNN *L* = 1 denotes the transferred single-residue decoder reference. Gains are differences from *α* = 1 calculated before rounding. Bold marks the highest mean in each weight column. RSA denotes relative solvent accessibility.

**Table S6:**
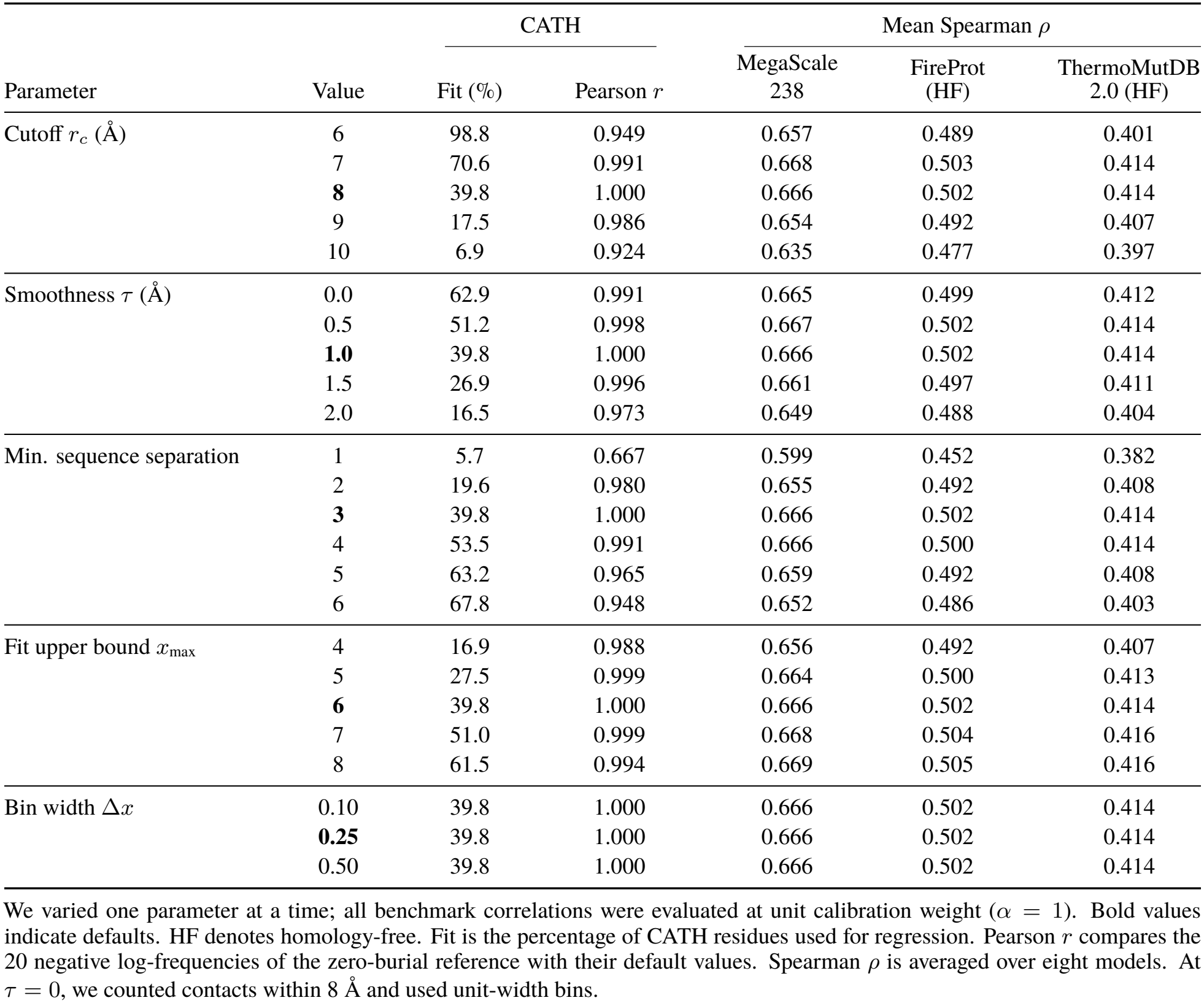
Sensitivity to Geometric Parameters.

|  |  | CATH |  | Mean Spearman *ρ* |  |  |
| Parameter | Value | Fit (%) | Pearson *r* | MegaScale<br>238 | FireProt<br>(HF) | ThermoMutDB<br>2.0 (HF) |
|---|---|---|---|---|---|---|
| Cutoff *r*<sub>*c*</sub> (Å) | 6 | 98.8 | 0.949 | 0.657 | 0.489 | 0.401 |
|  | 7 | 70.6 | 0.991 | 0.668 | 0.503 | 0.414 |
|  | **8** | 39.8 | 1.000 | 0.666 | 0.502 | 0.414 |
|  | 9 | 17.5 | 0.986 | 0.654 | 0.492 | 0.407 |
|  | 10 | 6.9 | 0.924 | 0.635 | 0.477 | 0.397 |
| Smoothness *τ* (Å) | 0.0 | 62.9 | 0.991 | 0.665 | 0.499 | 0.412 |
|  | 0.5 | 51.2 | 0.998 | 0.667 | 0.502 | 0.414 |
|  | **1.0** | 39.8 | 1.000 | 0.666 | 0.502 | 0.414 |
|  | 1.5 | 26.9 | 0.996 | 0.661 | 0.497 | 0.411 |
|  | 2.0 | 16.5 | 0.973 | 0.649 | 0.488 | 0.404 |
| Min. sequence separation | 1 | 5.7 | 0.667 | 0.599 | 0.452 | 0.382 |
|  | 2 | 19.6 | 0.980 | 0.655 | 0.492 | 0.408 |
|  | **3** | 39.8 | 1.000 | 0.666 | 0.502 | 0.414 |
|  | 4 | 53.5 | 0.991 | 0.666 | 0.500 | 0.414 |
|  | 5 | 63.2 | 0.965 | 0.659 | 0.492 | 0.408 |
|  | 6 | 67.8 | 0.948 | 0.652 | 0.486 | 0.403 |
| Fit upper bound *x*<sub>max</sub> | 4 | 16.9 | 0.988 | 0.656 | 0.492 | 0.407 |
|  | 5 | 27.5 | 0.999 | 0.664 | 0.500 | 0.413 |
|  | **6** | 39.8 | 1.000 | 0.666 | 0.502 | 0.414 |
|  | 7 | 51.0 | 0.999 | 0.668 | 0.504 | 0.416 |
|  | 8 | 61.5 | 0.994 | 0.669 | 0.505 | 0.416 |
| Bin width Δ*x* | 0.10 | 39.8 | 1.000 | 0.666 | 0.502 | 0.414 |
|  | **0.25** | 39.8 | 1.000 | 0.666 | 0.502 | 0.414 |
|  | 0.50 | 39.8 | 1.000 | 0.666 | 0.502 | 0.414 |

We varied one parameter at a time; all benchmark correlations were evaluated at unit calibration weight (*α* = 1). Bold values indicate defaults. HF denotes homology-free. Fit is the percentage of CATH residues used for regression. Pearson *r* compares the 20 negative log-frequencies of the zero-burial reference with their default values. Spearman *ρ* is averaged over eight models. At *τ* = 0, we counted contacts within 8 Å and used unit-width bins.

**Table S7:** ProteinGym Spearman’s *ρ* across Phenotypes and Mutation Depths.

| *A. Functional categories* |  |  |  |  |  |  |  |
| Model | Score | Stability | Activity | Expression | Organismal fitness | Binding | Overall |
|---|---|---|---|---|---|---|---|
| ESM-2 (650M) | Raw | 0.523 | 0.431 | 0.415 | 0.368 | **0.337** | 0.415 |
|  | ZB | **0.624** | **0.441** | **0.426** | **0.387** | 0.323 | **0.440** |
| GEMME | Raw | 0.519 | **0.482** | **0.438** | **0.452** | **0.383** | **0.455** |
|  | ZB | **0.597** | 0.446 | 0.402 | 0.430 | 0.289 | 0.433 |
| StructureDCA | Raw | 0.549 | **0.484** | **0.432** | **0.445** | **0.419** | **0.466** |
|  | ZB | **0.642** | 0.471 | 0.420 | 0.416 | 0.320 | 0.454 |
| ESM-IF1 | Raw | 0.624 | 0.368 | 0.407 | 0.324 | **0.389** | 0.422 |
|  | ZB | **0.696** | **0.384** | **0.424** | **0.337** | 0.354 | **0.439** |
| ProteinMPNN | Raw | 0.631 | 0.350 | **0.449** | 0.313 | **0.334** | 0.416 |
|  | ZB | **0.738** | **0.353** | 0.442 | **0.317** | 0.289 | **0.428** |
| Pythia | Raw | 0.629 | 0.332 | 0.427 | 0.314 | **0.338** | 0.408 |
|  | ZB | **0.725** | **0.346** | **0.439** | **0.326** | 0.296 | **0.426** |
| ProSST-2048 | Raw | 0.651 | **0.460** | **0.513** | **0.421** | **0.431** | **0.495** |
|  | ZB | **0.709** | 0.446 | 0.469 | 0.407 | 0.382 | 0.483 |
| S3F | Raw | 0.594 | **0.468** | 0.472 | 0.413 | **0.404** | 0.470 |
|  | ZB | **0.661** | 0.466 | **0.473** | **0.417** | 0.343 | **0.472** |
| *Mean* | Raw | 0.590 | **0.422** | **0.444** | **0.381** | **0.379** | 0.443 |
|  | ZB | **0.674** | 0.419 | 0.437 | 0.379 | 0.325 | **0.447** |
| *B. Mutation depth* |  |  |  |  |  |  |  |
| Model | Score | D1 | D2 | D3 | D4 | D5+ |  |
| All assays |  | 217 | 69 | 11 | 11 | 9 |  |
| Stability assays |  | 66 | 51 | 0 | 0 | 0 |  |
| ESM-2 (650M) | Raw | 0.423 | 0.248 | 0.205 | 0.163 | **0.218** |  |
|  | ZB | **0.468** | **0.403** | **0.225** | **0.164** | 0.187 |  |
| GEMME | Raw | 0.448 | 0.276 | **0.330** | **0.341** | **0.414** |  |
|  | ZB | 0.448 | **0.436** | 0.290 | 0.287 | 0.358 |  |
| StructureDCA | Raw | 0.462 | 0.318 | **0.350** | **0.382** | **0.434** |  |
|  | ZB | **0.472** | **0.489** | 0.344 | 0.348 | 0.392 |  |
| ESM-IF1 | Raw | 0.440 | 0.349 | 0.301 | **0.294** | **0.358** |  |
|  | ZB | **0.472** | **0.459** | **0.303** | 0.276 | 0.331 |  |
| ProteinMPNN | Raw | 0.442 | 0.325 | 0.251 | **0.245** | **0.320** |  |
|  | ZB | **0.474** | **0.516** | **0.253** | 0.223 | 0.288 |  |
| Pythia | Raw | 0.430 | 0.342 | 0.253 | **0.255** | **0.309** |  |
|  | ZB | **0.470** | **0.475** | **0.256** | 0.229 | 0.283 |  |
| ProSST-2048 | Raw | 0.511 | 0.384 | **0.305** | **0.271** | **0.317** |  |
|  | ZB | **0.513** | **0.491** | 0.261 | 0.217 | 0.286 |  |
| S3F | Raw | 0.485 | 0.328 | 0.331 | **0.293** | **0.337** |  |
|  | ZB | **0.508** | **0.439** | **0.332** | 0.266 | 0.286 |  |
| *Mean* | Raw | 0.455 | 0.322 | **0.291** | **0.280** | **0.338** |  |
|  | ZB | **0.478** | **0.464** | 0.283 | 0.251 | 0.301 |  |

Values are Spearman’s *ρ* before (Raw) and after (ZB) unit-weight zero-burial calibration; bold indicates the higher value in each pair (tied values are not bolded). In Panel A, assay correlations are averaged within UniProt entries and then equally across entries within each phenotype, and Overall is the unweighted mean across the five phenotypes. In Panel B, D1–D4 denote one to four substitutions per variant and D5+ denotes five or more; an assay can contribute to multiple depths, and correlations at each depth are averaged within UniProt–phenotype groups and then equally across groups.

**Table S8:** Scale-Matched Calibration on FireProt (HF)

|  | Mean Δ*ρ* |  |  |
| Relative correction strength, *λ* | Self-supervised | Supervised | Biophysical |
|---|---|---|---|
| 0.1 | +0.026 | +0.002 | 0.000 |
| 0.2 | +0.046 | −0.001 | −0.003 |
| 0.3 | +0.062 | −0.007 | −0.008 |
| 0.4 | +0.072 | −0.016 | −0.014 |
| 0.5 | +0.078 | −0.025 | −0.021 |
| 0.6 | +0.081 | −0.035 | −0.028 |
| 0.7 | +0.081 | −0.045 | −0.035 |
| 0.8 | +0.078 | −0.055 | −0.042 |
| 0.9 | +0.075 | −0.065 | −0.049 |
| 1.0 | +0.070 | −0.074 | −0.056 |
| *Model-specific maximum gain* |  |  |  |
| Mean | +0.084 | +0.003 | +0.006 |
| Range | 0.047–0.131 | 0.000–0.010 | 0.000–0.012 |

Δ*ρ* denotes the change in Spearman’s *ρ* relative to raw scores. Values are averaged within the three model groups shown in Figure S2B (16 self-supervised models, 6 supervised models, and 2 biophysical methods). Model-specific maxima were determined post hoc over the full grid from 0 to 1 in increments of 0.025.

